# Hidden Sequence-Level Batches and Analytical Multiverse Variability Jointly Govern Reproducibility in Public 16S rRNA Microbiome Studies: A Repository Audit and 1,440-Specification Benchmark

**DOI:** 10.64898/2026.12.28.777058

**Authors:** Sora Kato, Shoji Nishimura

**Affiliations:** Graduate School of Human Sciences, Waseda University, 2-579-15 Mikajima, Tokorozawa, Saitama 359-1192, Japan; Faculty of Human Sciences, Waseda University, 2-579-15 Mikajima, Tokorozawa, Saitama 359-1192, Japan

**Keywords:** 16S rRNA amplicon sequencing, microbiome metadata quality, Minimum Information about any (x) Sequence, hidden batch effects, multiverse analysis, differential abundance analysis, variance partitioning

## Abstract

**Background:** Reusing public 16S rRNA datasets underpins microbiome biomarker discovery, yet generic calls for metadata harmonization and multi-method testing lack an end-to-end priority ranking.

**Results:** Auditing 8,783 unique public 16S BioSamples (407 BioProjects) and 400 native BioSample XMLs revealed 56.77% sample-level (57.91% BioProject-weighted) Minimum Information about any (x) Sequence compliance; among human XMLs, 1.0% used canonical `host_disease` (2.17% study-weighted), 27.0% buried labels in custom keys or titles, and 72.0% omitted clinical status. Propagating three harmonized metadata states (categorical collection year) across 48 pipelines, 288 multivariate variance models with dispersion checks, and 1,440 multivariable differential abundance specifications across two mechanistic boundary gut cohorts exposed a two-layer batch in autism cohort `PRJNA642975` despite complete demographics and uniform published wet-lab protocols: an undocumented read-length split (82.2% of cases at 184–190 bp versus 100.0% of controls at 250 bp) plus a 2018-versus-2019 wave. Full adjustment and 250 bp restriction (*n* = 49; homogeneous dispersion) both abolished *Bacteroides* depletion (96.7% to 0.0%) and reversed *Akkermansia* to depletion; year-matched 2019-only contrasts (*n* = 16) confirmed 24.08%–37.39% variance from read length alone. Descriptive orthogonal decomposition across three balanced blocks established context-dependent regime inversion: estimator choice led uniform PRJEB34168 (33.99%; 34.86% rank) whereas metadata curation dominated PRJNA642975 (43.72%; 43.41% rank), with QIIME 2 versioning at 0.00%.

**Conclusions:** Our actionable four-stage curation, sequence-forensics, and 8–16-specification minimal multiverse protocol translates these thresholds into reproducible clinical practice.

**Key Points:**

- Direct parsing of 400 native BioSample XMLs alongside 8,783 ENA amplicon records shows that canonical MIxS `host_disease` tags appear in only 1.0% of human records (2.17% BioProject-weighted across 92 studies), while 27.0% bury clinical labels in custom keys/titles and 72.0% omit them completely.
- Sequence forensics in autism cohort `PRJNA642975` uncovered a two-layer batch (82.2% of cases at 184–190 bp vs. 100.0% of controls at 250 bp, plus a 2018-vs.-2019 wave); full `M2` control and 250 bp restriction (*n* = 49; `betadisper` *p* = 0.824) both abolished *Bacteroides* depletion (96.7% to 0.0%) and reversed *Akkermansia* to depletion, while 2019-only contrasts (*n* = 16) isolated 24.08%–37.39% read-length variance.
- Three-block orthogonal sum-of-squares decomposition (native log_2_ FC and rank-η^2^) reveals context-dependent regime inversion: multivariable DAA choice leads uniform cohorts (33.99%; 34.86% rank-η^2^; categorical year 20.97%), whereas metadata/batch curation dominates sequence-compromised archives (43.72%; 43.41% rank-η^2^) and QIIME 2 versioning adds 0.00%, motivating our four-stage curation and 8–16-specification minimal multiverse protocol.

## Background

Public nucleotide archives constitute the empirical backbone for secondary microbiome discovery and cross-cohort validation [1, 2]. Major repositories—including the Sequence Read Archive (SRA), the European Nucleotide Archive (ENA), and NCBI BioSample— preserve raw sequencing reads alongside sample context. Microbiome meta-analysis is a quantitative synthesis approach characterized by pooling raw reads and sample annotations across independent studies to distinguish reproducible disease signatures from cohort-specific noise [3]. Analytical multiverse analysis is a systematic sensitivity framework characterized by executing all defensible preprocessing and statistical modeling specifications on identical raw datasets [4, 5]. This framework quantifies how scientific conclusions depend on researcher degrees of freedom. Because 16S rRNA gene amplicon sequencing remains cost-effective across clinical and environmental microbiology, thousands of case-control cohorts enter public archives each year [6]. Trustworthy secondary inference therefore requires both high-integrity repository metadata and stable computational workflows.

The Genomic Standards Consortium established the Minimum Information about any (x) Sequence (MIxS) checklists to standardize biological and environmental descriptors across repositories [1]. Nevertheless, repository-scale evaluations conducted between 2023 and 2026 have documented persistent gaps in MIxS compliance across global and regional collections. Audits of ENA and BioSample submissions have shown that key host attributes—such as clinical diagnosis, age, sex, and body mass index (BMI)—are frequently omitted [1, 7, 8, 2]. Submitters also routinely displace clinical variables into arbitrary free-text columns or mask missing values with placeholder strings like `missing` and `not applicable`. Computational teams have introduced several automated frameworks to alleviate manual curation bottlenecks. Recent solutions include tier-based FAIR standards [9], metadata-managed workflow engines [6], rule-based normalization toolkits such as `BioMetaHarmonizer` [10], and large language model (LLM) extraction pipelines [11, 7, 12, 13].

Concurrently, benchmarking studies have revealed pronounced analytical variability at individual stages of the 16S bioinformatic and statistical workflow. At the primary processing stage, choices among amplicon sequence variant (ASV) denoisers (`DADA2`, `Deblur`) and operational taxonomic unit (OTU) clustering tools (`VSEARCH`, `Swarm`) reshape feature richness [14, 15, 16, 17, 18]. Quality-trimming thresholds and reference databases (`SILVA 138.2`, `SILVA 138`, `Greengenes2 2024.09`, legacy `Greengenes 13_8`, and `GTDB`) similarly alter unclassified read rates and genus assignments [19, 20, 21, 22, 23, 24]. At the downstream statistical stage, multi-cohort benchmarks have shown that popular differential abundance analysis (DAA) estimators—including `ALDEx2`, `ANCOM-BC2`, `DESeq2`, `LinDA`, and `MaAsLin2`—often yield divergent sets of significant taxa [25, 26, 27, 28, 29, 30]. These discrepancies reflect differing assumptions regarding library-size scaling, zero handling, compositional bias correction, scale uncertainty, and prevalence filtering [31, 32, 33, 34].

Despite these advances, simply noting that metadata curation and analytical choices both influence microbiome results offers little practical guidance when clinical investigators must decide where to invest curation effort or which minimal specifications to execute. Four concrete methodological gaps prevent investigators from establishing a quantitative priority ranking across public microbiome workflows. Most repository metadata audits stop at descriptive completeness percentages without propagating raw versus curated metadata states into ecological and differential abundance models [7, 8, 2]. Conversely, automated text harmonizers inspect only declared BioSample strings. These tools therefore remain blind to undocumented technical batches—such as heterogeneous primer stripping or truncated read lengths—embedded directly inside archived FASTQ files even when primary clinical publications report uniform wet-lab extraction and amplification protocols [10, 12]. Furthermore, published benchmarks typically vary DAA estimators on a single count matrix or swap reference databases under a single statistical test [26, 5, 24]. Consequently, the field lacks a balanced, assumption-transparent end-to-end variance decomposition comparing metadata curation, denoising, taxonomy, software versioning, prevalence filtering, and multivariable DAA on a unified native effect-size scale to identify which axes dominate under intact versus sequence-compromised archive regimes. Finally, cross-database comparisons rarely distinguish superficial nomenclature drift—such as `Greengenes2` clade suffixes (`Bacteroides_H_857956`) versus `SILVA` (`Bacteroides`)—from genuine sequence reclassification [19].

In this study, we unite repository-scale metadata auditing, raw sequence-level batch forensics, dispersion-checked and year-disentangled sensitivity testing, and end-to-end multiverse benchmarking within one empirical investigation. At Tier 1, we audit 8,783 unique public 16S rRNA BioSamples across 407 BioProjects, pairing sample-level and BioProject-weighted API metrics with direct native XML parsing of 400 stratified BioSamples. At Tier 2, rather than estimating an uninformative population average across heterogeneous studies, we design an exhaustive mechanistic boundary benchmark contrasting two peer-reviewed human gut 16S V4 case-control cohorts that both reported uniform single-kit wet-lab protocols yet bracket opposing archival failure regimes. The first boundary regime features uniform raw FASTQ read geometry alongside non-random BMI missingness and five discrete multi-year collection waves (`PRJEB34168`, multiple sclerosis, n = 65) [35], whereas the second features 100.0% demographic completeness alongside an undocumented FASTQ read-length and primer-trimming split compounded by a two-year collection wave (`PRJNA642975`, autism spectrum disorder, n = 86) [36]. Homogeneous-length, year-matched, and read-length-matched sub-cohort experiments cleanly separate disease effects, sequence truncation, and temporal batches without regression artifacts. Across 48 primary pipelines, 288 main plus 432 sensitivity PERMANOVA models, 336 PERMDISP (`betadisper`) tests, and 1,440 converged multivariable DAA specifications, we establish context-dependent regime inversion across three strictly balanced descriptive orthogonal variance decompositions on native log_2_ FC and nonparametric rank scales, and translate these empirical thresholds into an immediately executable four-stage curation, sequence-forensics, and 8–16-specification minimal multiverse protocol for clinical researchers (Box 1).

## Data Description

This study integrates two complementary public microbiome data resources curated for full local and cloud reproducibility. At Tier 1, we assembled a deduplicated repository-wide metadata benchmark comprising 8,783 unique Illumina 16S rRNA amplicon BioSamples across 407 BioProjects retrieved from the European Nucleotide Archive (ENA) across human gut (*n* = 4, 500), human non-gut (*n* = 1, 486), soil (*n* = 1, 484), and aquatic (*n* = 1, 313) habitats [1, 2], paired with BioProject-weighted sensitivity metrics and a deterministic stratified sample of 400 native BioSample XML documents retrieved directly from the EBI/ENA Browser XML API. At Tier 2, we curated MD5-verified paired-end Illumina V4 (`515F–806R`) raw FASTQ archives (302 files; 1.365 GB), three harmonized sample-metadata matrices (`M0`, `M1`, `M2`), 48 primary pipeline feature and genus count tables, 1,440 multivariable differential abundance outputs, 720 community PERMANOVA models, and 336 PERMDISP (`betadisper`) evaluations across two published clinical case-control cohorts: relapsing-remitting multiple sclerosis (`PRJEB34168` / `ERP117035`, *n* = 65) [35] and pediatric autism spectrum disorder (`PRJNA642975` / `SRP269299`, *n* = 86) [36]. All derived datasets, environment lockfiles, unit-tested scripts, and SHA256 checksums are openly archived for reuse in benchmarking metadata harmonizers and differential abundance workflows.

## Analyses

### Repository-Scale Metadata Audit and Native BioSample XML Verification Separate Schema Omission From API Indexing Gaps

Table 1 summarizes MIxS-12 structural compliance across all 8,783 deduplicated public 16S rRNA BioSamples (407 BioProjects). Figure 1 integrates standardized ENA `read_run` metrics with our 400-sample stratified native BioSample XML audit, lexical entropy profiles, and spatiotemporal consistency checks. Across the standardized `read_run` projection, mean valid compliance across the 12 mandatory proxy fields reached 56.77% at the sample level and **57.91% on a BioProject-weighted basis** across all 407 studies (Figure 1A). Machine-populated sequencing fields (`instrument_platform` and `library_strategy`) achieved 100.00% completeness under both weighting schemes. Conversely, clinical host fields were sparsely indexed (`host_sex`: 5.17% sample-level / 4.30% BioProject-weighted; `host_body_site`: 2.82% / 2.95%; `host_status_or_disease`: 0.00% / 0.00%). Mean MIxS-12 valid compliance in human strata (`human_gut`: 54.93%; `human_non_gut`: 54.83%) consequently lagged behind environmental strata (`soil`: 60.24%; `aquatic`: 61.35%; Figure 1D).

**Figure 1.**
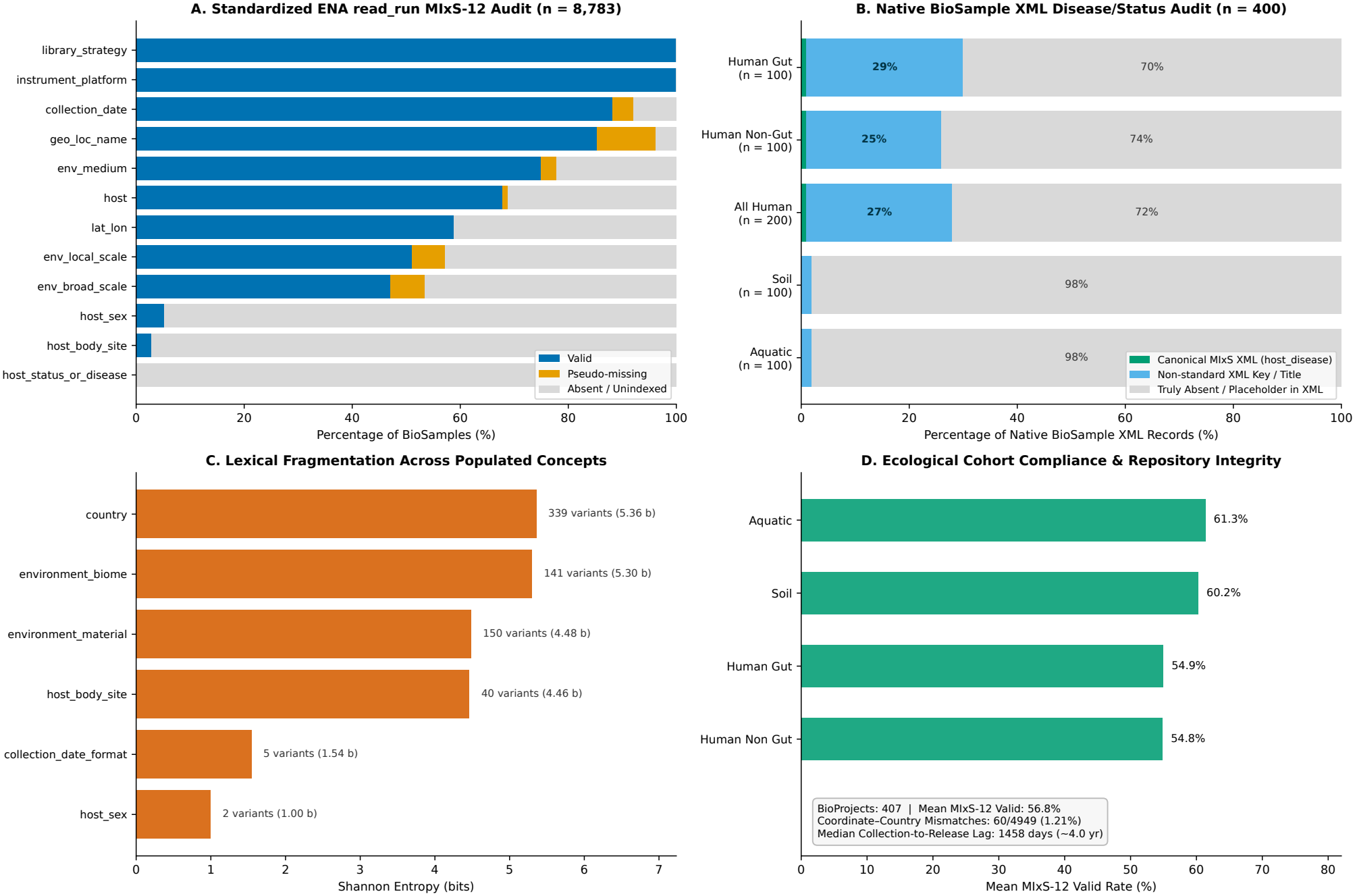
Tier 1 metadata quality audit across 8,783 public 16S rRNA BioSamples (407 BioProjects) and 400 native BioSample XML documents. (A) Standardized ENA `read_run` compliance separating valid values, pseudo-missing placeholders, and absent/unindexed fields across 12 MIxS proxy attributes. (B) Direct native BioSample XML verification (*n* = 400; 100 per cohort) classifying clinical disease/status annotations into canonical MIxS XML tags, non-standard XML keys or sample titles, and truly absent/placeholder records. (C) Lexical Shannon entropy and variant counts across populated concepts. (D) Cohort-level mean MIxS-12 compliance and repository-wide consistency benchmarks.

**Table 1.** Standardized ENA read_run MIxS-12 compliance across 8,783 deduplicated public 16S rRNA BioSamples (407 BioProjects) separated into valid entries, pseudo-missing placeholders, and absent/unindexed attributes (BioProject-weighted study mean across 407 BioProjects: 57.91%).

| MIxS-12 Proxy Attribute | All Valid (%) | Pseudo-Missing (%) | Absent / Unindexed (%) | Human Gut Valid (%) | Soil Valid (%) | Aquatic Valid (%) |
|---|---|---|---|---|---|---|
| instrument_platform | 100.00 | 0.00 | 0.00 | 100.00 | 100.00 | 100.00 |
| library_strategy | 100.00 | 0.00 | 0.00 | 100.00 | 100.00 | 100.00 |
| collection_date | 88.22 | 3.84 | 7.95 | 87.87 | 92.59 | 97.03 |
| geo_loc_name | 85.28 | 10.93 | 3.79 | 80.96 | 89.49 | 90.56 |
| env_medium | 75.01 | 2.78 | 22.21 | 69.84 | 93.73 | 86.14 |
| host | 67.79 | 1.05 | 31.16 | 97.96 | 0.74 | 7.54 |
| lat_lon | 58.82 | 0.00 | 41.18 | 43.56 | 77.76 | 86.67 |
| env_local_scale | 51.09 | 6.06 | 42.86 | 36.20 | 85.11 | 84.01 |
| env_broad_scale | 47.03 | 6.47 | 46.50 | 32.60 | 83.49 | 84.23 |
| host_sex | 5.17 | 0.00 | 94.83 | 7.84 | 0.00 | 0.00 |
| host_body_site | 2.82 | 0.00 | 97.18 | 2.31 | 0.00 | 0.00 |
| host_status_or_disease | 0.00 | 0.00 | 100.00 | 0.00 | 0.00 | 0.00 |
| **Mean Across 12 Fields** | **56.77** | **2.59** | **40.64** | **54.93** | **60.24** | **61.35** |

Direct parsing of 400 stratified native BioSample XML documents resolved the exact contribution of API projection limits versus submitter omission (Figure 1B). Across the 200 human BioSample XMLs (`100 human_gut` and `100 human_non_gut`, spanning 92 unique human BioProjects with top-10 studies holding 35.0% of samples), canonical MIxS `host_disease` tags were validly populated in **only 1.0% (2/200)** of records (`1.0%` in each human stratum; **2.17% BioProject-weighted**). This result confirmed that the 0.00% `read_run` fill rate did not conceal widespread MIxS compliance. Instead, **27.0% (54/200)** of human XMLs (`29.0%` in `human_gut`; `25.0%` in `human_non_gut`; **26.09% BioProject-weighted**) buried clinical labels inside non-standard XML tags or free-text <`TITLE`> strings (24 samples). Frequent non-standard tags included abbreviated `host_disease_stat` (12 samples), `ref_biomaterial` (7), and `Group` (5). The remaining **72.0% (144/200)** of human XMLs (`70.0%` in `human_gut`; `74.0%` in `human_non_gut`; **71.74% BioProject-weighted**) lacked any clinical status annotation or contained only placeholders even in raw XML. Native XML parsing likewise recovered unindexed `sex` tags in an additional 9.5% of human samples (11.23% BioProject-weighted; leaving 85.0% of `human_gut` XMLs without sex records) and found valid age or BMI attributes in 33.0% of `human_gut` and 10.0% of `human_non_gut` XMLs.

Placeholder inflation, lexical dispersion, and spatiotemporal errors compounded structural missingness across all 8,783 BioSamples. Pseudo-missing tokens accounted for 10.93% of `geo_loc_name` entries overall (17.18% in `human_gut`), 6.47% of `env_broad_scale`, and 6.06% of `env_local_scale` (Figure 1A). Populated fields displayed substantial Shannon entropy (Figure 1C), led by `country` (5.36 bits; 339 variants mixing country names with institutional addresses) and `environment_biome` (5.30 bits; 141 variants). Similarly, `environment_material` spanned 150 variants (4.48 bits), splitting stool across `feces`, `stool`, and `fecal material` while propagating the typo `intesitinal biome` across 358 BioSamples, and `host_body_site` spanned 40 variants (4.46 bits). Bounding-box verification of 4,949 coordinate-bearing BioSamples flagged 60 geographic contradictions (1.21%), primarily East-West longitude sign inversions placing Japanese (`PRJDB12221`, `-135.71`) and Korean (`PRJNA848005`,`-129.01`) samples into the Pacific Ocean. Median collection-to-release lag reached 1,457.5 days (∼4.0 years; Figure 1D).

Temporal stratification of all 8,783 BioSamples by both `first_public` release year and `collection_year` (`tier1_temporal_stratification.json`) ruled out pre-MIxS archival era confounding as an explanation for lower human compliance. Every audited record (`8,783/8,783`; 100.0%) was publicly released during 2014–2026—years after MIxS 1.0 (2011)—and only 4.80% (`422/8,783`; 242 human and 180 environmental) were collected in or before 2011. Dated collection timelines (`7,748/8,783`; 88.2%) overlapped closely across cohorts (`human_gut` median `2017` [IQR `2015–2018`]; `human_non_gut 2019` [`2017–2020`]; `soil 2017` [`2014–2018`]; `aquatic 2017` [`2015–2017`]), as did `first_public` release years (`human_gut` median `2021`; `human_non_gut 2022`; `soil 2020`; `aquatic 2022`). Stratified by release era, sample-level human MIxS-12 compliance lagged environmental cohorts across all three MIxS milestones and widened in the most recent era: 58.12% versus 60.76% (`+2.64` percentage points [pp]) in `2014–2017` (`n = 759`; BioProject-weighted 52.08% versus 57.17%), 59.01% versus 63.59% (`+4.58` pp) in `2018–2021` (`n = 3,861`; BioProject-weighted 57.25% versus 61.24%), and 50.91% versus 57.80% (`+6.89` pp) in `2022–2026` (`n = 4,163`; BioProject-weighted 57.85% versus 55.64%, reflecting large recent human deposits dropping in `env_medium` [`-27.15` pp], `lat_lon` [`-23.50` pp], `geo_loc_name` [`-19.22` pp], and `env_local_scale` [`-14.14` pp]). Canonical `host_status_or_disease` remained 0.00% in every release and collection era. Restricting symmetrically to the eight shared universal non-host fields removed host-attribute denominator asymmetry and revealed a persistent environmental lead across every release era (`2014–2017`: 90.29% versus 74.64%, `+15.65` pp; `2018–2021`: 95.28% versus 74.18%, `+21.10` pp; `2022–2026`: 85.93% versus 63.16%, `+22.77` pp; overall 90.65% versus 68.69%, `+21.96` pp). Stratifying by `collection_year` confirmed the same pattern across *≤*`2011` (65.19% versus 53.51%), `2012–2017` (63.06% versus 55.24%), and `2018–2021` (63.10% versus 58.82%), whereas only the small `2022–2026` collection tail (`n = 282`, subject to the 4.0-year median archival lag) inverted modestly (51.41% versus 55.84%) and undated records (14.80% of human versus 5.33% of environmental BioSamples) showed the lowest compliance (45.06% and 30.09%).

### Sequence-Level Forensics Uncover Compound Read-Length and Temporal Batches and Reshape Community Beta-Diversity

Programmatic profiling of all 302 raw paired-end FASTQ files prior to denoising uncovered a sharp technical contrast between the two clinical cohorts that was invisible in BioSample XML and SRA RunInfo tables. In `PRJEB34168` (RRMS versus healthy, n = 65), every sample contained uniform 251 *×* 251 bp paired-end reads with 515F and 806R primers already stripped (0/65 retaining primers), confirming homogeneous upstream sequencing preparation despite non-linear multi-year sampling (`2013–2017`).

In contrast, `PRJNA642975` (ASD versus NT, n = 86) exhibited a **two-layer compound batch structure** aligning strongly with ASD diagnosis. First, an undocumented bimodal split in R1 read length and 515F primer trimming affected 82.2% of ASD cases: every neurotypical control (41/41; 100.0%) and only eight of 45 ASD cases (17.8%) contained full-length 250 *×* 250 bp reads bearing a four-base pad plus intact 515F (`CCCA` + GTGYCAGCMGCCGCGGTAA) on R1 and intact 806R on R2, whereas 37 of 45 ASD cases (29 at 184 bp and 8 at 190 bp) had 515F partially or fully removed, shifting R1 5’ start coordinates six to ten bases downstream inside V4. Second, all 29 of the 184 bp ASD samples originated from the 2018 collection wave, whereas the 8 shortened 190 bp ASD cases, all 8 full-length 250 bp ASD cases, and all 41 full-length 250 bp NT controls originated from 2019.

Table 2 and Figure 2 quantify how harmonized metadata curation (`M0`, `M1`, `M2`), categorical `collection_year` adjustment, complete-case BMI deletion (`n = 52`), and `betadisper` dispersion diagnostics reshaped marginal PERMANOVA inference across all 24 primary pipelines per cohort. In `PRJEB34168` (Figure 2A), multivariate dispersion was completely homogeneous across disease groups in every pipeline (`betadisper` 0.0% significant; median *p* = 0.344 Bray-Curtis, 0.510 Aitchison in full `n = 65`; *p* = 0.330 / 0.289 in complete-case `n = 52`). Unadjusted `M0` (`4.17%` Bray-Curtis, 100.0% significant; `3.33%` Aitchison, 95.8% significant) and age-and-sex-adjusted `M1` (`3.87%` / `3.36%`, 100.0% significant) indicated moderate MS separation. Crucially, modeling the five discrete collection waves (`2013–2017`; df = 4) properly as a categorical factor in `M2` reduced marginal MS *R*^2^ by roughly one-third—to **2.48%** on Bray-Curtis (**0.0% significant**, median *p* = 0.110) and **2.26%** on Aitchison (**54.2% significant**, median *p* = 0.046). Notably, the five-level `collection_year` term itself was not statistically significant at the community level relative to its null random expectation of 4/64 = 6.25% (Bray-Curtis *R*^2^ = 6.33%, mean *F* = 1.04, median *p* = 0.395, 0.0% significant; Aitchison *R*^2^ = 6.96%, mean *F* = 1.15, median *p* = 0.099, 8.3% significant). Because `2013` contained only one healthy control (`n = 1`) versus eight MS cases (χ^2^ *p* = 0.0018), `case_binary` shared 35.6% of its variance with covariates (VIF = 1.55), mechanically scaling Type-III marginal disease *R*^2^ by roughly 1/1.55 (`3.87%` to `2.49%` expected versus `2.48%` observed) while still altering individual genus-level estimates across collection years. Comparing full-sample `M2` against complete-case deletion (`n = 52`, excluding the 13 healthy controls missing BMI) revealed strong dropout inflation: unadjusted `CC_unadjusted` inflated Bray-Curtis disease *R*^2^ by 24.5% (to `5.19%`, 100.0% significant), whereas categorical-year-adjusted `CC_adjusted` restored disease *R*^2^ to **2.53%** on Bray-Curtis (`0.0%` significant, median *p* = 0.172) and **2.60%** on Aitchison (`41.7%` significant, median *p* = 0.052), matching imputed `M2` closely.

**Figure 2.**
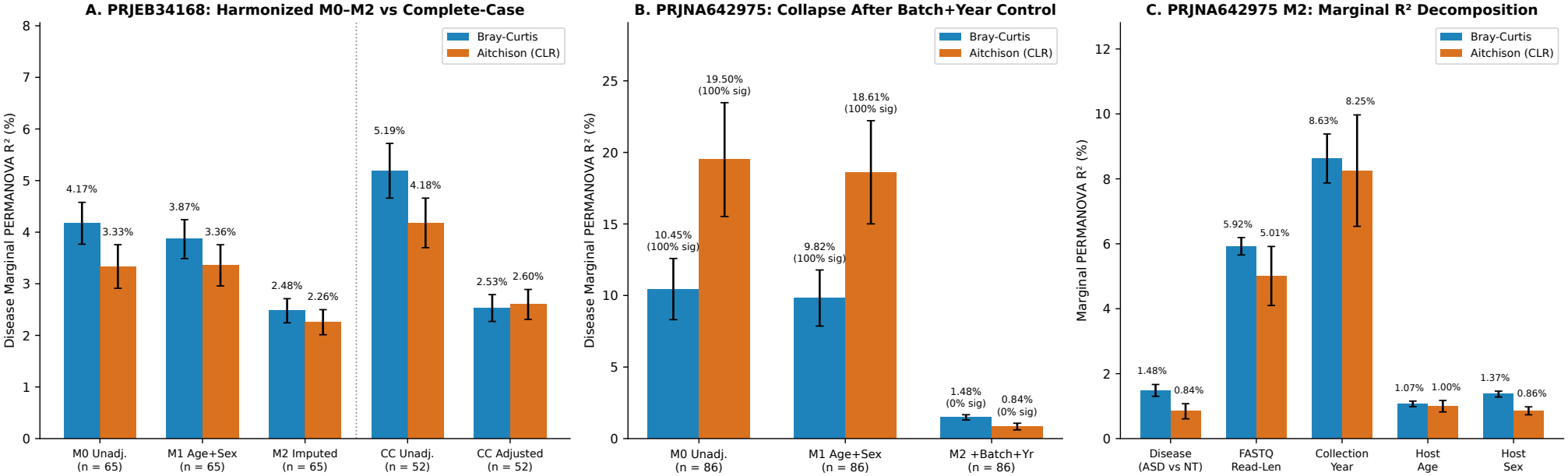
Community-level beta-diversity sensitivity across 24 primary pipelines per cohort. (A) `PRJEB34168` comparing harmonized full-cohort states (`M0, M1`, categorical-year `M2`; *n* = 65) against complete-case BMI deletion (`CC Unadj`. and categorical-year `CC Adjusted`; *n* = 52). (B) `PRJNA642975` showing persistence of inflated disease *R*^2^ after demographic adjustment (`M1`) and complete loss of statistical significance after jointly adjusting for the undocumented FASTQ batch and collection year (`M2`). (C) Marginal PERMANOVA *R*^2^ decomposition in `PRJNA642975 M2`, comparing ASD status against FASTQ read-length batch, categorical collection year (2018 vs. 2019), host age, and host sex.

**Table 2.** Marginal PERMANOVA variance explained (*R*^2^, analytical mean *±* SD across 24 primary pipelines), significance rates (*p* < 0.05), and unadjusted PERMDISP (`betadisper`) dispersion heterogeneity rates across harmonized metadata states (`M0, M1, M2`), complete-case BMI deletion (`CC`), and year- and batch-disentangled `PRJNA642975` sub-cohorts. Unadjusted PERMDISP evaluates raw two-group dispersion on each row’s sample subset independently of regression covariates (`M0`–`M2` share the same full-cohort dispersion test).

| Analytical Regime | *n* | Model Covariates | Bray–Curtis *R*<sup>2</sup><br>(Mean ± SD, %) | BC Sig.<br>(%) | Aitchison *R*<sup>2</sup><br>(Mean ± SD, %) | Aitch.<br>Sig. (%) | Unadj. PERMDISP<br>(BC / Ait, %) |
|---|---|---|---|---|---|---|---|
| PRJEB34168 **(MS vs. Healthy Controls,** *n* = 65**; Complete-Case BMI** *n* = 52**)** |  |  |  |  |  |  |  |
| M0 **Unadjusted** | 65 | None | 4.17 ± 0.41 | 100.0 | 3.33 ± 0.42 | 95.8 | 0.0 / 0.0 |
| M1 **Demographics** | 65 | Age, sex | 3.87 ± 0.38 | 100.0 | 3.36 ± 0.40 | 100.0 | 0.0 / 0.0 |
| M2 **Full Imputed** | 65 | Age, sex, BMI (imp.), cat. year | **2.48 ± 0.23** | **0.0** | **2.26 ± 0.24** | **54.2** | 0.0 / 0.0 |
| CC Unadjusted | 52 | None (complete-case BMI) | 5.19 ± 0.53 | 100.0 | 4.18 ± 0.48 | 100.0 | 0.0 / 0.0 |
| CC Adjusted | 52 | Age, sex, BMI, cat. year | 2.53 ± 0.26 | 0.0 | 2.60 ± 0.29 | 41.7 | 0.0 / 0.0 |
| PRJNA642975 **(ASD vs. Neurotypical Controls,** *n* = 86**)** |  |  |  |  |  |  |  |
| M0 **Unadjusted** | 86 | None | 10.45 ± 2.14 | 100.0 | 19.50 ± 3.98 | 100.0 | **100.0 / 100.0** |
| M1 **Demographics** | 86 | Age, sex | 9.82 ± 1.96 | 100.0 | 18.61 ± 3.60 | 100.0 | **100.0 / 100.0** |
| M2 **Batch+Year Adj.** | 86 | Age, sex, FASTQ batch, cat. year | **1.48 ± 0.18** | **0.0** | **0.84 ± 0.23** | **0.0** | **100.0 / 100.0** |
| 250 bp Only (ASD vs NT) | 49 | Age, sex (batch- & year-free) | 4.07 ± 0.40 | 54.2 | 4.40 ± 0.61 | 100.0 | **0.0 / 0.0** |
| ASD 2019 Only (Short vs 250) | 16 | None (pure read-len., year fixed) | **24.08 ± 0.89** | **100.0** | **37.39 ± 2.38** | **100.0** | **0.0** / 75.0 |
| ASD Short Only (2018 vs 2019) | 37 | None (pure year, read-len. fixed) | **16.96 ± 0.93** | **100.0** | **16.05 ± 3.43** | **100.0** | 16.7 / **100.0** |
| ASD All (Short vs 250, Yr-Adj.) | 45 | Age, sex, cat. year (disease fixed) | **9.31 ± 0.43** | **100.0** | **7.63 ± 1.63** | **100.0** | 79.2 / **100.0** |

In `PRJNA642975` (Figure 2B), unadjusted `M0` indicated a massive community-wide ASD effect explaining 10.45% of Bray-Curtis variance and 19.50% of Aitchison variance (100.0% significant across all 24 pipelines). However, `betadisper` exposed extreme multivariate dispersion heterogeneity in the full cohort (100.0% of pipelines *p* = 0.001; Bray-Curtis median *F* = 34.93; Aitchison median *F* = 384.17, with ASD mean centroid distance 23.34 versus NT 11.50), confirming that shortened reads nearly doubled apparent ASD community spread. Harmonized demographic adjustment (`M1`: `age + sex`) left disease *R*^2^ nearly unchanged (`9.82%` Bray-Curtis; `18.61%` Aitchison; 100.0% significant), showing that curating declared host demographics cannot neutralize sequence-level or temporal batch confounding. Jointly adjusting for `fastq_read_len_batch` and categorical `collection_year` in full-rank `M2` collapsed marginal ASD *R*^2^ to **1.48%** on Bray-Curtis and **0.84%** on Aitchison, reducing significance from 100.0% to **0.0% (0/24 pipelines)** on both metrics. Within those same `M2` models (Figure 2C), categorical `collection_year` (`8.63%` Bray-Curtis; `8.25%` Aitchison; 100.0% significant) and `fastq_read_len_batch` (`5.92%` Bray-Curtis; `5.01%` Aitchison; 100.0% significant) exceeded ASD diagnosis by factors of 4.0 to 9.8, whereas host age (`1.07%` / `1.00%`) and sex (`1.37%` / `0.86%`) remained non-significant across all 24 pipelines.

### Collinearity-Free, Year-Matched, and Read-Length-Matched Contrasts Disentangle Two-Layer Batch Reversals

To confirm that biomarker disappearance and directional sign flips in `M2` did not reflect collinear regression artifacts—and to isolate physical read-length truncation from the 2018-versus-2019 collection wave—Table 3 and Figure 3 compare full-cohort `M0`, `M1`, and `M2` models against our four targeted sub-cohort experiments across all 24 primary pipelines and five multivariable DAA estimators.

**Figure 3.**
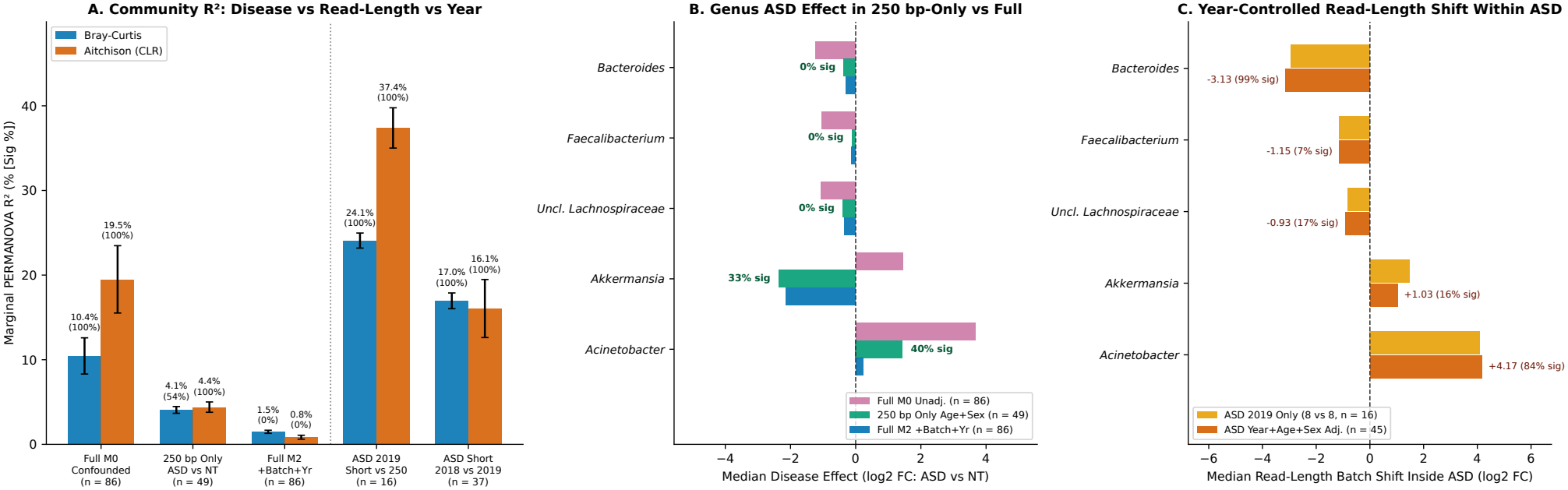
Disentangling two-layer compound batch confounding in `PRJNA642975` across 24 primary pipelines and five multivariable DAA estimators. (A) Marginal PERMANOVA *R*^2^ comparing confounded full-cohort `M0` (*n* = 86), batch- and year-free 250 bp-only ASD versus NT restriction (*n* = 49; homogeneous `betadisper`), full `M2` (+batch +categorical year, *n* = 86), year-matched 2019-only ASD read-length contrast (8 short vs. 8 long, *n* = 16), and read-length-matched short-only ASD collection-year contrast (29 in 2018 vs. 8 in 2019, *n* = 37). (B) Genus-level ASD median log_2_ fold changes (10% prevalence threshold) comparing confounded `M0`, homogeneous `250 bp`-only restriction (`age + sex` adjusted), and full `M2`. (C) Year-controlled read-length batch shift inside ASD patients (10% prevalence threshold) comparing pure 2019-only restriction (*n* = 16) and year-plus-demographics-adjusted ASD models (*n* = 45).

**Table 3.** Genus-level differential abundance sensitivity (*q* < 0.05) across harmonized `M0`, `M1`, and categorical-year `M2` states (up to 240 specifications per state) paired with disentangled sub-cohort restrictions (`250 bp`-only ASD vs. NT, *n* = 49; year-matched 2019-only ASD read-length contrast, *n* = 16; read-length-matched short-only ASD 2018 vs. 2019 contrast, *n* = 37) and complete-case (`CC`, *n* = 52) validation.

| Genus | Published Claim | M0 Unadj.<br>(+pos/-neg) | M1 Age+Sex<br>(+pos/-neg) | M2 Full Adj.<br>(+pos/-neg) | Disentangled Sub-Cohort / CC Validation<br>(10% Prev., 120 Specs) |
|---|---|---|---|---|---|
| PRJEB34168 **(MS,** *n* = 65**)** |  |  |  |  |  |
| *Coprococcus* | Depleted in MS [35] | 9.2% (+0/-22) | 9.6% (+0/-23) | **0.0% (**+0/-0**)** | CC_unadj 15.8% (-19) → CC_adj **0.0%** (med −1.80) |
| *Bacteroides* | Not significant | 5.8% (+14/-0) | **0.0% (**+0/-0**)** | **0.0% (**+0/-0**)** | CC_unadj 4.2% → CC_adj **0.0%** (med +0.48) |
| *Paraprevotella* | Not significant | 15.7% (+0/-36) | 26.6% (+0/-51) | 23.5% (+16/-38) | CC_adj: 20.0% (+4/-19, med −4.83); M2 flip = ANCOM-BC2 vs DESeq2 |
| PRJNA642975 **(ASD,** *n* = 86**)** |  |  |  |  |  |
| *Bacteroides* | Depleted in ASD [36] | 96.7% (+0/-232) | 99.2% (+0/-238) | **0.0% (**+0/-0**)** | 250 bp: **0.0%** (med −0.36); **2019 Read-Len**: **78.3% (**-2.96**)**; **2018 vs 2019 Year**: **88.3% (**+2.65**)** |
| *Faecalibacterium* | Core commensal | 96.7% (+0/-232) | 92.1% (+0/-221) | **0.0% (**+0/-0**)** | 250 bp: **0.0%** (med −0.11); 2019 Read-Len: 5.8% (-1.14); Short Year: **0.0%** (+0.12) |
| Uncl. *Lachnospiraceae* | Depleted in ASD [36] | 66.2% (+30/-129) | 67.5% (+28/-134) | **2.1% (**+0/-5**)** | 250 bp: **0.0%** (med −0.39); 2019 Read-Len: 15.8% (-0.83); Short Year: 5.0% (+0.40) |
| *Akkermansia* | Mucin-degrading | 63.8% (+153/-0) | 42.7% (+96/-0) | **40.0% (**+0/-96**)** | 250 bp Adj.: **32.5% (**+0/-39**,** −2.35**)** (Unadj.: 5.8%); **Short Year**: **80.0% (**+3.57**)**; 2019 Read-Len: +1.49 |
| *Prevotella* | Gut enterotype | 12.0% (+24/-0) | 7.1% (+14/-0) | **38.8% (**+0/-76**)** | 250 bp: **21.0% (**+0/-21**,** −1.86**)**; **Short Year**: **60.0% (**+2.75**)**; 2019 Read-Len: 1.0% (+0.50) |
| *Acinetobacter* | Opportunistic | 100.0% (+240/-0) | 100.0% (+240/-0) | 18.3% (+12/-32) | 250 bp: 40.0% (+16/-0, +1.44, 40 specs); **2019 Read-Len**: **91.7% (**+4.10**)**; Short Year: 5.0% (+0.10) |

Restricting `PRJNA642975` strictly to homogeneous full-length `250 bp` 2019 samples (`8` ASD versus `41` NT; n = 49; requiring neither a batch nor a year covariate) eliminated the full-cohort dispersion explosion entirely (`betadisper` 0.0% significant; Bray-Curtis median *p* = 0.606; Aitchison median *p* = 0.824, ASD mean distance 11.39 versus NT 11.19). Inside this dispersion-homogeneous sub-cohort, community ASD *R*^2^ fell from 10.45% / 19.50% (`M0`) to 4.07% on Bray-Curtis (54.2% significant, median *p* = 0.049) and 4.40% on Aitchison (100.0% significant, median *p* = 0.003; Figure 3A), establishing that the residual 4.40% Aitchison difference reflects a genuine centroid shift rather than dispersion bias. Simultaneously, reported ASD depletions of *Bacteroides* [36], *Faecalibacterium*, and unclassified *Lachnospiraceae* [36] fell to **0.0% (0/120) significance** under both unadjusted and age-and-sex-adjusted models (median log_2_ FC = −0.36, −0.11, and −0.39; Figure 3B), matching `M2` (`0/240` for *Bacteroides* and *Faecalibacterium*). Furthermore, *Akkermansia* and *Prevotella* reversed to **ASD depletion** (*Akkermansia*: median log_2_ FC = −2.35, 32.5% significant [`+0/-39`] after `age + sex` adjustment and −2.02, 5.8% [`+0/-7`] unadjusted; *Prevotella*: −1.86, 21.0% significant [`+0/-21`]), matching `M2` (`-2.14` and `-2.03`) and refuting their apparent enrichment under `M0` (`+153/-0` and `+24/-0`).

Separating the within-ASD contrast by collection year uncovered a striking **two-layer taxon-specific confounding mechanism** (Figure 3A, C; Table 3):

- **Layer 1 — Pure Read-Length Truncation (**`ASD 2019 Only`**: 8 short vs. 8 long, n = 16; confirmed by year-adjusted** `n = 45`): Holding both ASD diagnosis and 2019 collection year strictly constant, R1 truncation alone explained **24.08%** of Bray-Curtis variance (`100.0%` significant; homogeneous dispersion, `betadisper` 0.0% significant, median *p* = 0.120) and **37.39%** of Aitchison variance (`100.0%` significant; `betadisper` 75.0% significant, median *F* = 5.26, *p* = 0.032). At the genus level, read-length truncation directly collapsed ***Bacteroides*** by **-2.96** log_2_ **FC** (78.3% significant, `+0/-94`; **-3.13**, 99.2% significant in year-adjusted `n = 45`) and exploded ***Acinetobacter*** by **+4.10** log_2_ **FC** (91.7% significant, `+110/-0`; **+4.17**, 84.2% significant in year-adjusted `n = 45`).
- **Layer 2 — Pure 2018-versus-2019 Collection Wave (**`ASD Short Only`**: 29 in 2018 vs. 8 in 2019, n = 37)**: Holding both ASD diagnosis and 184–190 bp read length constant, collection year independently explained **16.96%** of Bray-Curtis variance (`100.0%` significant; `betadisper` 16.7% significant) and **16.05%** of Aitchison variance (`100.0%` significant; `betadisper` 100.0% significant, median *F* = 34.80, *p* = 0.001). Critically, the 2018 wave strongly inflated ***Akkermansia*** (**+3.57** log_2_ **FC**, 80.0% significant, `+96/-0`), ***Prevotella*** (**+2.75**, 60.0% significant, `+60/-0`), and ***Bacteroides*** (**+2.65**, 88.3% significant, `+106/-0`), while leaving *Acinetobacter* unchanged (`+0.10`, 5.0% significant). Thus, omitting `collection_year` had partially canceled opposing truncation (`-2.96`) and 2018-wave (`+2.65`) shifts on *Bacteroides* within ASD while attributing 2018-wave enrichment of *Akkermansia* and *Prevotella* entirely to read length. Including both batches in `M2` also shifted *Acinetobacter*’s median `M2` effect slightly positive (`+0.22`, `+12/-32`), although estimator-dependent sign instability persisted under collinearity relative to `250 bp` restriction (`+1.44`, `+16/-0` across the 40 specifications [8 `VSEARCH_97` pipelines *×* 5 DAA methods; significant only in `LinDA` (8/8) and `MaAsLin2` (8/8)] where *Acinetobacter* exceeded 10% prevalence).

### Upstream Bioinformatic Interactions, Taxon Dropout, Nomenclature Drift, and Multiverse Sign-Flip Landscapes

All 48 primary pipelines (106 logged steps) completed serially in 6.25 compute hours with 100.0% sample retention (`65/65` and `86/86`) and a global peak RSS of 6,128.49 MB (5.98 GiB; 0/106 steps exceeding 14 GB). Upstream pipeline stages interacted strongly before statistical testing. In `PRJEB34168`, tightening `DADA2` truncation from `QC_lenient` (`truncQ = 2`, `240/220` bp) to `QC_strict` (`truncQ = 20`, `220/200` bp) discarded 96.1% of merged non-chimeric reads (2,659,776 to 103,661 reads; median 41,448 to 1,438 reads/sample) and cut ASV richness from 2,034 to 670 because `truncQ = 20` cleaved reads at the earliest Q20 base prior to overlap merging. By contrast, `Deblur` (2.52M versus 2.58M reads) and `VSEARCH_97` (3.32M versus 3.32M reads) were invariant to `minQ = 20`. In bimodal `PRJNA642975`, de-novo 97% `VSEARCH` clustering inflated feature counts 12-fold to 18-fold (27,345–31,133 OTUs; 1,371–2,676 canonical genera) relative to `DADA2` (2,246–2,879 ASVs) and `Deblur` (1,644–1,692 sOTUs), amplifying downstream multiple-testing penalties.

Taxonomic database choice and naming conventions introduced substantial divergence. Legacy `Greengenes 13_8` left 14.78–21.77% of reads unclassified at the genus rank compared with 1.44–4.26% under `Greengenes2 2024.09` and 2.94–8.26% under `SILVA 138 / 138.2`. Comparing `SILVA 138.2` against `Greengenes2 2024.09` on identical `DADA2 QC_lenient` ASVs yielded raw genus Jaccard similarity of only 0.1936 (`PRJEB34168`: 229 versus 369 raw genera) and 0.1744 (`PRJNA642975`: 357 versus 532 raw genera). Stripping `Greengenes2` polyphyletic suffixes into `canonical_genus` raised Jaccard overlap by **+0.1452** (to 0.3389) and **+0.1486** (to 0.3229), indicating that nearly half of raw cross-database disagreement stems from nomenclature formatting rather than sequence reclassification.

Across all 1,440 secondary multivariable DAA specifications (`100.0%` specification-level convergence; 471,990 total taxon rows; 424,225 finite tests), transparent auditing of taxon-level missingness revealed two distinct method-specific dropout patterns. First, `ANCOM-BC2` returned `NA` effect sizes (explicitly masked to `NA` for *p*-value and BH-FDR calculation so unestimated taxa did not inflate multiple-testing denominators) for **45**,**850 sparse taxon rows** (`1,274` in `PRJEB34168` [2.72%–6.07%]; `44,576` in `PRJNA642975` [64.45%–66.01%], spanning 72.06% of `VSEARCH_97` rows alongside 41.99% of `DADA2` and 52.45% of `Deblur` rows where one group contained all zeros), reducing median valid genera per specification in `PRJNA642975` from 243.0 to 113.5–123.0. Second, `DESeq2`’s default Cook’s distance outlier filter censored *p*-values to `NA` in **1**,**915 rows** (`1,021` in `PRJEB34168 M1` [11.80%]; `894` in `PRJNA642975 M1/M2` [1.83%–2.09%]), excluding outlier-prone genera such as *Paraprevotella* and *Akkermansia* from strictly complete-grid subsets.

Among finite tests, genus-level inference displayed pervasive pipeline sensitivity (Figure 4). Every ever-significant genus in both cohorts (`369/369` in `PRJEB34168`; `2,513/2,513` in `PRJNA642975`) switched between BH-FDR significance (*q* < 0.05) and non-significance in at least one specification (**100.0% extremal significance-flip rate**; mean per-specification disagreement rate 0.064 in `PRJEB34168` and 0.269 in `PRJNA642975`). Even with FWL-compliant multivariable `MaAsLin2` and categorical year control, **63 of 369 ever-significant genera in** `PRJEB34168` **(17.07%)** and **328 of 2**,**513 ever-significant genera in** `PRJNA642975` **(13.05%)** underwent **statistically significant directional sign flips**, achieving *q* < 0.05 in both positive and negative directions (Figure 4). In `PRJEB34168`, contested taxa included *Paraprevotella* (`+16/-125`, where `M2` positive calls arose exclusively from `ANCOM-BC2` [median `+7.29` among 16 significant calls; overall `M2` median `-1.43`] while negative calls arose from unshrunk `DESeq2` [median `-18.01` among 38 significant calls; overall `M2` median `-13.07`] under five-level categorical year adjustment), unclassified *Enterobacteriaceae* (`+49/-34`), and *Eubacterium ruminantium* group (`+15/-68`). Meanwhile, previously reported MS-depleted genera [35] maintained negative overall medians (*Coprococcus* −1.68; unclassified *Ruminococcaceae* −0.47) yet reached significance in only 6.25% (`45/720`) and 3.26% (`21/645`) of specifications—dropping to 0.0% in categorical-year `M2`. In `PRJNA642975`, contested genera included *Acinetobacter* (`+492/-32`), *Sphingomonas* (`+467/-12`), *Paraprevotella* (`+134/-281`), *Akkermansia* (`+249/-96`), and unclassified *Lachnospiraceae* (`+58/-268`).

**Figure 4.**
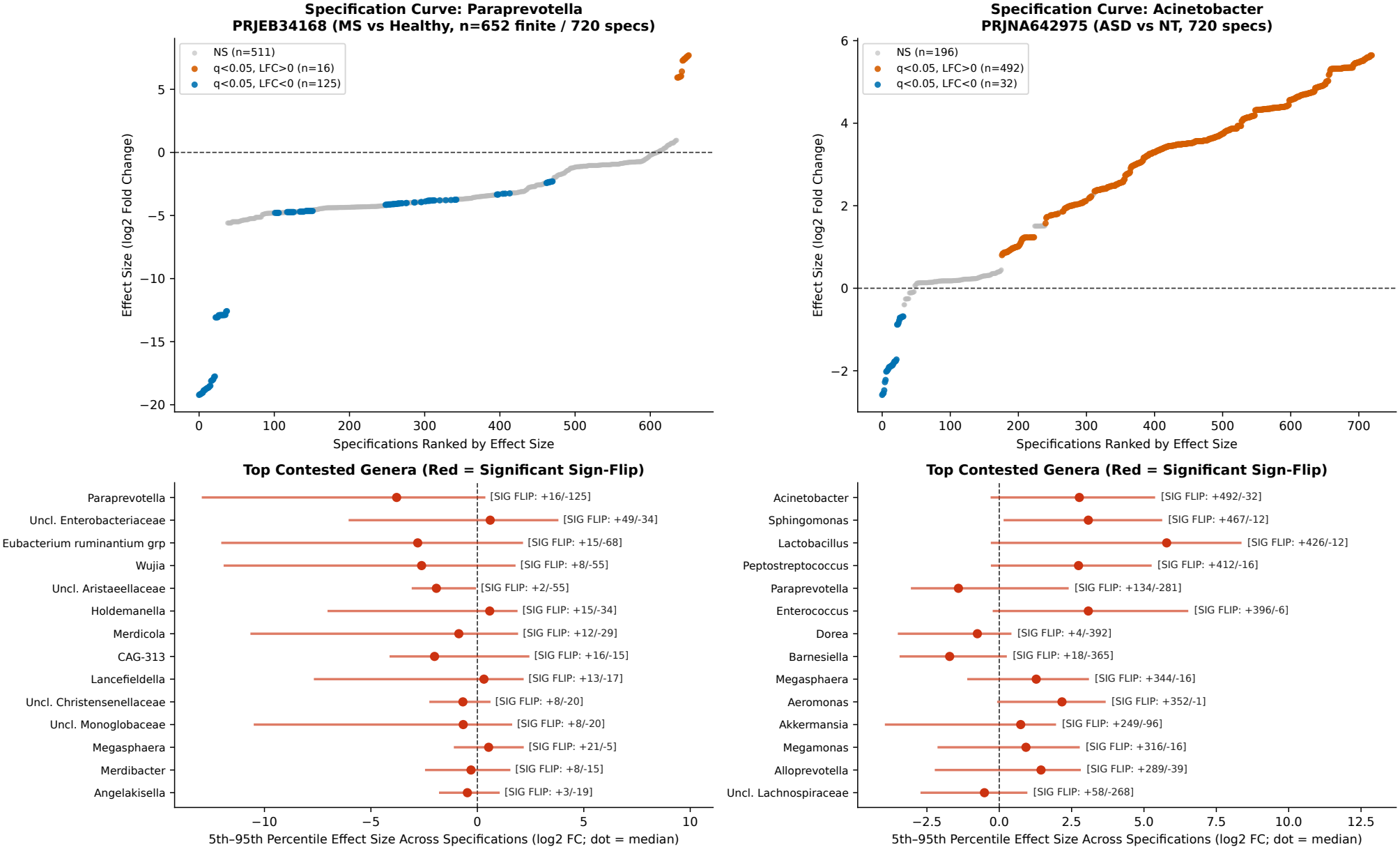
Multiverse specification curves and significant directional sign-flip distributions across 720 multivariable specifications per cohort (`ALDEx2, ANCOM-BC2, DESeq2, LinDA, MaAsLin2`). Top panels display ranked log_2_ fold-change curves colored by BH-FDR significance and direction for representative contested genera (*Paraprevotella* in `PRJEB34168`; *Acinetobacter* in `PRJNA642975`). Bottom panels plot 5th–95th percentile effect-size intervals and significant positive/negative counts (`+pos/-neg`) for the 14 most contested core genera per cohort.

### Single-Axis Concordance and Three-Block Descriptive Orthogonal Variance Decomposition

Table 4, Figure 5, and Figure 6 synthesize single-axis perturbation concordance alongside our three strictly balanced descriptive orthogonal sum-of-squares decompositions on native log_2_ FC, nonparametric rank-transformed η^2^, and `-log10(p)` across all 24 primary pipelines.

**Figure 5.**
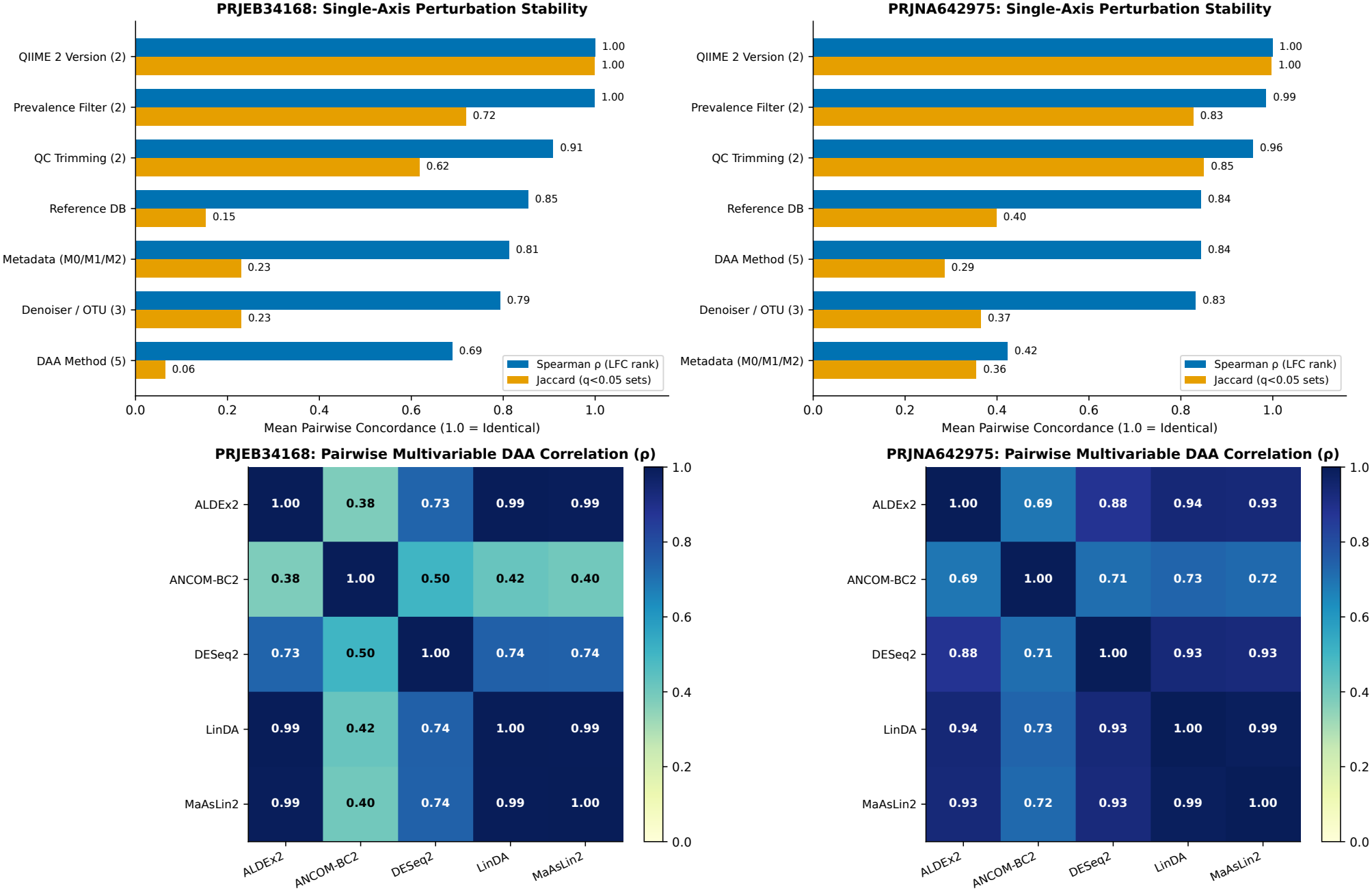
Cross-axis concordance across 1,440 multivariable specifications. Top panels show mean pairwise Spearman ρ (effect-size rank correlation) and non-empty Jaccard overlap (*q* < 0.05 genus sets) when varying one axis at a time while holding all other six axes constant. Bottom panels display 5 *×* 5 pairwise Spearman ρ heatmaps across `ALDEx2, ANCOM-BC2, DESeq2, LinDA`, and `MaAsLin2` on identical input tables and metadata models.

**Figure 6.**
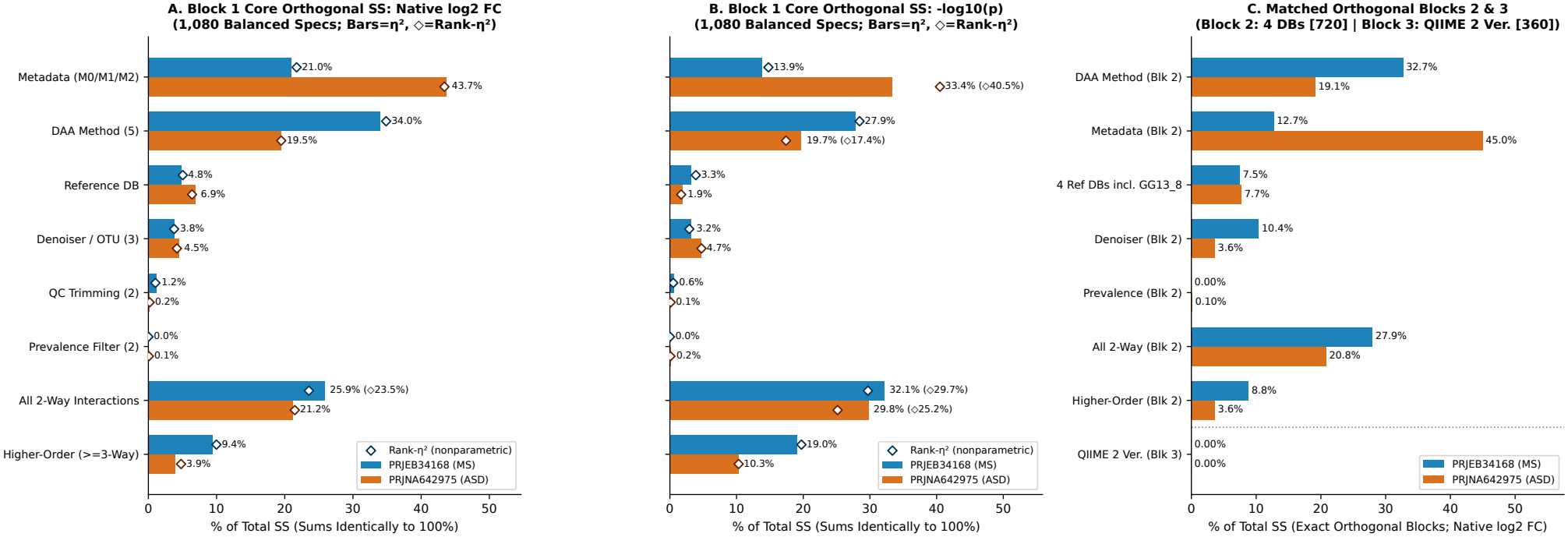
Descriptive orthogonal sum-of-squares variance decomposition across core gut genera without normality or singular random-effects assumptions. (A) Block 1 balanced 6-axis core (1,080 specifications; all 15 two-way interactions plus *≥* 3-way residual) for native log_2_ FC (bars = η^2^ ; hollow diamonds = nonparametric rank-transformed η^2^). (B) Block 1 orthogonal decomposition for capped statistical evidence (`-log10 p`; bars = η^2^ ; diamonds = rank-η^2^). (C) Strictly balanced matched-block extensions on native log_2_ FC: Block 2 (720 specifications incorporating legacy `Greengenes 13_8`) and Block 3 (360 specifications isolating `QIIME 2 2026.10` versus `2024.5`).

**Table 4.** Single-axis pairwise concordance (mean non-empty Jaccard similarity of *q* < 0.05 sets and Spearman ρ) and descriptive orthogonal sum-of-squares variance decomposition (η^2^, median across core genera, and nonparametric rank-transformed η^2^, summing identically to 100.0%) across Block 1 (1,080 balanced core specs, all 15 two-way pairs), Block 2 (720 4-DB specs incl. `Greengenes 13_8`), and Block 3 (360 QIIME 2 version-isolation specs).

|  | PRJEB34168 **(MS,** *n* = 65**)** |  |  |  | PRJNA642975 **(ASD,** *n* = 86**)** |  |  |  |
| Analytical Factor /<br>Component | Jaccard /<br>ρ | Native LFC<br>η<sup>2</sup> [Med] (%) | Rank LFC<br>η<sup>2</sup> (%) | -log10 p<br>η<sup>2</sup> [Rank] (%) | Jaccard /<br>ρ | Native LFC<br>η<sup>2</sup> [Med] (%) | Rank LFC<br>η<sup>2</sup> (%) | -log10 p<br>η<sup>2</sup> [Rank] (%) |
|---|---|---|---|---|---|---|---|---|
| **DAA Method (5)** | **0.065 / 0.689** | **33.99** [35.27] | **34.86** | **27.85** [28.45] | **0.286** / 0.844 | 19.51 [16.67] | 19.48 | 19.72 [17.41] |
| **Metadata (**M0**/**M1**/**M2**)** | 0.229 / 0.813 | 20.97 [21.28] | 21.74 | 13.87 [14.78] | 0.355 / **0.423** | **43.72** [52.51] | **43.41** | **33.36** [40.50] |
| **Reference DB (3 core)** | 0.153 / 0.854 | 4.80 [0.16] | 5.05 | 3.25 [3.89] | 0.399 / 0.844 | 6.92 [0.02] | 6.40 | 1.88 [1.70] |
| **Denoiser / OTU (3)** | 0.230 / 0.793 | 3.84 [2.30] | 3.78 | 3.21 [2.91] | 0.365 / 0.832 | 4.48 [2.36] | 4.19 | 4.70 [4.74] |
| **QC Trimming (2)** | 0.618 / 0.909 | 1.16 [0.40] | 1.03 | 0.61 [0.51] | 0.851 / 0.957 | 0.16 [0.04] | 0.19 | 0.08 [0.12] |
| **Prevalence Filter (2)** | 0.719 / 0.999 | 0.01 [0.01] | 0.01 | 0.03 [0.02] | 0.828 / 0.986 | 0.08 [0.06] | 0.07 | 0.21 [0.08] |
| **All 15 Two-Way Interactions** | — | **25.85** [25.14] | **23.54** | **32.14** [29.70] | — | **21.20** [17.40] | **21.47** | **29.79** [25.15] |
| **Higher-Order (**≥ 3**-Way)** | — | 9.38 [9.62] | 9.98 | 19.04 [19.73] | — | 3.92 [3.36] | 4.79 | 10.27 [10.31] |
| *Block 2: 4 DBs incl. GG 13_8* | *(360 specs/coh.)* | *7.45 (DAA 32.69)* | *7.44* | *4.80* [5.09] | *(360 specs/coh.)* | *7.74 (Meta 44.97)* | *6.94* | *4.23* [4.23] |
| *Block 3: QIIME 2 Version (2)* | **0.999 / 1.000** | **0.00** *(180 specs)* | **0.00** | **0.00** [0.00] | **0.997 / 1.000** | **0.00** *(180 specs)* | **0.00** | **0.00** [0.00] |

Block 1 spans 21 (PRJEB34168) and 33 (PRJNA642975) ubiquitous core genera across all 540 balanced cells per cohort; Block 2 spans 16 and 28 genera across 360 cells; Block 3 spans 61 and 85 genera across 180 cells.

Single-axis perturbation profiling (Figure 5, top panels) revealed near-complete invariance to `QIIME 2 Version` (`2026.10` versus `2024.5`: non-empty Jaccard = 0.999 and 0.997; Spearman ρ = 1.000 and 1.000 [`0.9995`]; sign agreement 99.97% and 99.73%). High rank stability also held across `Prevalence Filter` (ρ = 0.986–0.999) and `QC Trimming` (ρ = 0.909–0.957). Conversely, swapping `DAA Method` in `PRJEB34168` reduced mean non-empty Jaccard overlap to **0.065** (ρ = 0.689), while perturbing `Metadata` in `PRJNA642975` lowered rank correlation to ρ = 0.423 (Jaccard = 0.355). Pairwise 5 *×* 5 estimator correlation matrices (Figure 5, bottom panels) identified a tightly aligned compositional and log-linear triad uniting `ALDEx2`, `LinDA`, and `MaAsLin2` (ρ = 0.99 across all three pairs in `PRJEB34168`; ρ = 0.93–0.99 in `PRJNA642975`). In contrast, `DESeq2` showed moderate agreement (ρ = 0.73–0.74 and 0.88–0.93) and `ANCOM-BC2` (`pseudo_sens = FALSE`) diverged markedly from the other four estimators (ρ = 0.38–0.50 and 0.69–0.73).

Descriptive orthogonal sum-of-squares decomposition exposed a clear two-cohort inversion that remained completely invariant across native log_2_ FC, nonparametric rank-transformed η^2^, and df-adjusted ω^2^ (Figure 6A–C; Table 4). In sequencing-uniform `PRJEB34168` (Block 1, `21` ubiquitous core genera), **DAA Method** was the primary determinant of analytical variance, accounting for **33.99%** of native log_2_ FC sum of squares (median 35.27%; ω^2^ = 33.90%; nonparametric rank-η^2^ = 34.86%) and **27.85%** of `-log10(p)` (rank-η^2^ = 28.45%). Properly adjusting for non-linear categorical `collection_year` (`2013–2017`) raised **Metadata** to second place at **20.97%** (median 21.28%; rank-η^2^ = 21.74%), far ahead of `Reference DB` (4.80% mean; median 0.16%, reflecting strong right-skewness across reclassified taxa), `Denoiser` (3.84%), `QC` (1.16%), and `Prevalence` (0.01%). Conversely, in compound-batch `PRJNA642975` (Block 1, `33` core genera), **Metadata Curation** dominated analytical variability, explaining **43.72%** of native log_2_ FC variance (median 52.51%; ω^2^ = 43.70%; rank-η^2^ = 43.41%) and **33.36%** of `-log10(p)` (rising to **40.50%** under nonparametric rank-η^2^ once heavy-tailed *p*-value skewness and the 10^−16^ ceiling were neutralized). **DAA Method** ranked cleanly second in `PRJNA642975` (**19.51%** native log_2_ FC; 19.48% rank-η^2^; 19.72% `-log10 p`), followed by `Reference DB` (6.92% mean; median 0.02%) and `Denoiser` (4.48% mean; median 2.36%). Notably, our methodological diagnostic showed that standardizing effect sizes within each specification (`z-LFC`) artificially tripled `Denoiser` variance in `PRJNA642975` (from 4.48% to 12.86%) and halved `DAA` variance (from 19.51% to 8.49%) purely because `VSEARCH_97` (869.5 finite genera/spec, mean SD 1.04) shrunk the standardization denominator relative to `DADA2` (160.5 finite genera/spec, mean SD 1.78)—confirming why native log_2_ FC paired with rank-η^2^ is statistically essential.

Extracting all 15 two-way interactions captured **25.85%** (native log_2_ FC) and **32.14%** (`-log10 p`) of total variance in `PRJEB34168`, and **21.20%** and **29.79%** in `PRJNA642975`, reducing genuine *≥* 3-way higher-order interactions to just 9.38% and 3.92% on native log_2_ FC (Figure 6A–B). Dominant pairwise couplings mirrored cohort mechanics: `DAA` *×* `Metadata` (9.78% in `PRJEB34168`; 9.04% in `PRJNA642975`) and `DAA` *×* `Denoiser` (8.19% and 6.26%) led both cohorts, followed by `Denoiser` *×* `QC` (2.12%) and `DAA` *×* `RefDB` (2.24%) in `PRJEB34168` and `Metadata` *×* `RefDB` (2.09%) and `Metadata` *×* `Denoiser` (1.85%) in `PRJNA642975`. Across matched orthogonal extensions (Figure 6C; Table 4), **Block 2** (adding legacy `Greengenes 13_8`, 360 specs/cohort) increased `Reference DB` variance to **7.45%** (`PRJEB34168`) and **7.74%** (`PRJNA642975`) while maintaining identical top-factor dominance (`DAA = 32.69%` MS; `Metadata = 44.97%` ASD). **Block 3** (version isolation, 180 specs/cohort) confirmed **0.00%** variance from `QIIME 2 Version` across both cohorts and all four metrics with zero singular fits. Directly comparing independently executed `QIIME 2 2024.5.1` (`C22–C24`) and `2026.10.1` (`C12/C15/C18`) feature tables confirmed that Bioconductor `dada2` (`1.30.0` to `1.38.0`) produced identical ASV, canonical-genus, and read totals in both cohorts (`PRJEB34168`: `670` ASVs, `212` genera, `103,661` reads; `PRJNA642975`: `2,246` ASVs, `513` genera, `905,798` reads). Upgrading `vsearch` (`2.22.1` to `2.30.4`) altered only `1/2,337` OTUs (`1` read) in `PRJEB34168` and `5/27,350` OTUs (`8` reads) in `PRJNA642975` with identical canonical genus counts (`470` and `2,662`), whereas `q2-deblur` (whose core `deblur` binary remained fixed at `1.1.1`) differed by just `1–3` sOTUs (`1,707` versus `1,704` and `1,692` versus `1,691`, arising from upstream `vsearch merge-pairs` and `cutadapt 4.9` to `5.2` changes) with identical canonical genus counts (`349` and `378`). Accordingly, the 0.00% Block 3 version variance establishes end-to-end stability across major `dada2`, `vsearch`, `cutadapt`, `scikit-learn`, `R`, and `Python` upgrades under strictly matched CLI parameters and retrained classifiers, while excluding unpinned default parameter changes or breaking algorithmic rewrites. In `PRJEB34168`, restricting Blocks 2 and 3 to `QC_strict` elevated `Denoiser` variance to 10.40% and 16.93%, respectively (Figure 6C), because `truncQ = 20` discarded 96.1% of `DADA2` reads while leaving `Deblur` and `VSEARCH_97` intact, folding Block 1’s `Denoiser` *×* `QC` interaction directly into the conditional `Denoiser` main effect. Finally, our **within-database survivorship sensitivity check** (`58–60` ubiquitous genera/DB in `PRJEB34168`; `70–82` in `PRJNA642975`, eliminating cross-database naming filters) reproduced virtually identical hierarchies (`PRJEB34168`: DAA 36.24%–38.74%, Metadata 17.18%–20.04%, Denoiser 5.82%–7.37%; `PRJNA642975`: Metadata 42.97%–45.62%, DAA 19.69%–21.66%, Denoiser 6.53%–7.21%).

## Discussion

Uniting a repository-scale metadata and native XML audit (8,783 BioSamples and 400 parsed XML records, validated at both sample and BioProject levels) with a 1,440-specification multiverse benchmark, systematic `betadisper` diagnostics, and compound-batch sub-cohort experiments moves beyond the generic truism that batch effects and analytical methods matter. Rather than reiterating that pipeline choices alter microbiome results, our balanced orthogonal decomposition establishes the first end-to-end quantitative priority ranking and exposes **context-dependent regime inversion** across contrasting archival states. Without an empirical variance ranking, clinical investigators routinely misallocate effort toward negligible axes—such as freezing legacy `QIIME 2` environments (0.00% variance across major plugin upgrades) or sweeping 5% versus 10% prevalence cutoffs (0.01%–0.08% main-effect variance)—while leaving high-leverage archive defects unexamined. When raw sequencing geometry is uniform (`PRJEB34168`), downstream statistical estimator choice leads analytical variance (33.99% native log_2_ FC; 34.86% rank-η^2^; mean non-empty Jaccard overlap just 0.065), reinforcing single-stage DAA benchmarks [26, 27, 29, 33], while proper categorical modeling of multi-year collection waves contributes a substantial second share of genus-level effect-size variance (20.97%) even though the five-level `collection_year` term remained non-significant at the community PERMANOVA level (Bray-Curtis 6.33% versus 6.25% null expectation, *p* = 0.395) and attenuated marginal MS *R*^2^ primarily through shared covariate variance (VIF = 1.55). Conversely, when an undocumented preprocessing batch and temporal collection wave enter public FASTQ archives (`PRJNA642975`), metadata curation and compound batch modeling invert the hierarchy and dominate every bioinformatic and statistical choice (43.72% native log_2_ FC; 43.41% rank-η^2^; 40.50% rank `-log10 p`), more than double DAA method variance (19.51%). Sophisticated compositional estimators therefore cannot rescue studies compromised by unrecorded technical confounding [3].

Our direct XML audit, temporal stratification, and sequence-level forensics resolve three common misconceptions in public microbiome reuse. Comparing ENA `read_run` projections against native BioSample XML documents demonstrated that zero standardized `host_status_or_disease` indexing is not merely an API query artifact or a large-study clustering artifact. Temporal stratification across `2014–2026` (`100.0%` post-MIxS 1.0 releases; `90.65%` versus `68.69%` Shared-8 compliance across all release eras) further ruled out pre-MIxS archival era bias, demonstrating that human compliance gaps persisted—and widened at the sample level after 2022—despite successive MIxS revisions. Canonical MIxS `host_disease` tags were populated in only 1.0% of human BioSample XMLs (2.17% BioProject-weighted across 92 studies), whereas 27.0% (26.09% BioProject-weighted) scattered clinical labels across custom keys (`host_disease_stat`, `Group`, `ref_biomaterial`) or sample titles and 72.0% (71.74% BioProject-weighted) omitted clinical status altogether. Modern LLM harmonizers can recover the 27.0% of labels hidden in non-standard XML fields [11, 7, 12, 13]. Even so, text extractors cannot recover the missing 72.0% or detect technical discrepancies inside raw sequencing files. Furthermore, reviewing the original publications confirmed that both Tier 2 cohorts reported uniform single-kit wet-lab DNA extraction and 30-cycle V4 PCR protocols (`MoBio PowerSoil` with `AccuPrime` *Pfx* in `PRJEB34168` [35]; `QIAGEN DNeasy PowerSoil` with `KOD-Plus-Neo` and `TruSeq DNA PCR-Free` in `PRJNA642975` [36]). `PRJNA642975` therefore demonstrates that neither 100.0% demographic completeness nor uniform published wet-lab methods guarantee archive-level read uniformity. Because V4 amplicons span roughly 253 bp, stripping 515F and 6–10 downstream bases in 82.2% of ASD samples altered overlap geometry, doubled multivariate dispersion (`betadisper` Aitchison *F* = 384.17), and interacted with a distinct 2018-versus-2019 collection wave. Crucially, our disentangled sub-cohort experiments separated both batch layers cleanly: homogeneous 250 bp restriction (n = 49; homogeneous dispersion, `betadisper` *p* = 0.824) independently abolished *Bacteroides* and *Faecalibacterium* depletion (0.0% significant) and inverted *Akkermansia* and *Prevotella* to ASD depletion; pure 2019-only read-length contrasts (n = 16) confirmed 24.08%–37.39% community variance, -2.96 log_2_ FC *Bacteroides* loss, and +4.10 *Acinetobacter* inflation from read truncation alone; and short-read-only 2018-versus-2019 contrasts (n = 37) isolated 16.05%–16.96% variance and +3.57 *Akkermansia* enrichment from collection year alone.

### Operational Blueprint: Four-Stage Curation, Sequence Forensics, and Minimal Multiverse Protocol

To translate these empirical findings from diagnostic observations into routine clinical practice, Box 1 formalizes an executable four-stage curation, sequence-forensics, and minimal multiverse protocol for reusing public 16S rRNA cohorts. Every target attribute, quantitative red-flag trigger, and remediation rule in Box 1 derives directly from our repository audit ledgers and 1,440-specification sensitivity experiments. At Stage 1 (pre-download native XML curation), analysts must query beyond ENA `read_run` projections (`56.77%` sample-level / `57.91%` study-weighted MIxS-12 validity) and parse raw BioSample XML nodes—specifically custom keys such as `host_disease_stat`, `Group`, `ref_biomaterial`, `host_genotype`, <`TITLE`>, and `Submitter Id`—while filtering all 33 case-insensitive pseudo-missing placeholder tokens and prefixes, verifying `lat_lon` coordinates against country bounding boxes (`1.21%` mismatch rate), and checking `2014–2026` release and collection timelines (`68.69%` human versus `90.65%` environmental Shared-8 compliance) [6, 10]. Crucially, Stage 1 establishes an explicit operational boundary for automated NLP/LLM harmonizers: automated extractors can rescue the 27.0% of studies burying clinical labels in custom tags, whereas the 72.0% true-omission ceiling requires halting automated ingestion and retrieving primary publication supplementary tables. At Stage 2 (pre-denoising FASTQ sequence forensics), investigators must never assume that uniform published wet-lab extraction and PCR protocols imply uniform archived reads; per-sample R1/R2 read-length quantiles, 5’ `515F`/`806R` primer overhang rates, covariate missingness patterns (such as non-MCAR BMI missingness in `PRJEB34168`, Fisher’s exact *p* = 0.00087), and `collection_year` *×* `diagnosis` contingency tables must be cross-tabulated prior to denoising, paired with `vegan::betadisper` (*p* < 0.05) checks, homogeneous-length sub-cohort validation (`250 bp` restriction), and strictly categorical `factor(collection_year)` encoding.

Stages 3 and 4 of Box 1 show how our variance decomposition directly compresses analytical burden without sacrificing rigor. At Stage 3 (upstream processing and taxonomy hygiene), avoiding documented failure modes—specifically aggressive `DADA2 truncQ = 20` quality cleavage (`96.1%` read loss in `PRJEB34168`), de-novo 97% `VSEARCH` OTU inflation on bimodal read lengths (`12`–`18`-fold feature inflation in `PRJNA642975`), and unstripped `Greengenes2` polyphyletic clade suffixes (`Bacteroides_H_857956` to `Bacteroides`, recovering `+0.145` to `+0.149` Jaccard overlap) [19]—stabilizes primary feature matrices, while `0.00%` Block 3 variance across `QIIME` `2 2024.5` to `2026.10` (`dada2 1.30.0` to `1.38.0`, `vsearch 2.22.1` to `2.30.4`, `cutadapt 4.9` to `5.2`, and `scikit-learn 1.4.2` to `1.7.1`, with `deblur` core fixed at `1.1.1`) confirms that framework upgrades can proceed safely when CLI parameters and retrained classifiers remain matched, though unpinned default changes or breaking algorithmic rewrites still require version-controlled verification. At Stage 4, clinical researchers do not need to compute 1,440 specifications: because `DAA Method` (`19.51%–33.99%`), `Metadata/Batch` (`20.97%–43.72%`), and their pairwise couplings (`DAA` *×* `Metadata` `9.04%–9.78%`) dominate downstream uncertainty, crossing one or two clean ASV/sOTU pipelines with `M1` versus categorical-year/batch `M2` models, both `5%` and `10%` prevalence thresholds, and two orthogonal multivariable estimator families—one representative from the tightly correlated compositional/log-linear triad (`ALDEx2`, `LinDA`, or `MaAsLin2`; ρ = 0.93–0.99) paired with `ANCOM-BC2` or `DESeq2`—yields a practical **8–16-specification minimal multiverse** executable in minutes on a standard laptop [32, 34]. Pairing joint full-rank covariate estimation (rejecting non-MCAR complete-case deletion and FWL-violating two-stage residualization) with explicit `ANCOM-BC2`/`DESeq2` Cook’s dropout logging and repository ingestion of empirical FASTQ geometry quantiles ensures transparent biomarker reporting; furthermore, methodological multiverse benchmarks should partition variance on native effect-size scales paired with rank-transformed orthogonal blocks rather than within-specification z-scaling or singular two-level random-intercept REML models.

### Scope and Methodological Limitations

Several limitations frame the scope of these conclusions. Rather than estimating population-wide parameter averages across all human phenotypes, our Tier 2 benchmark intentionally selected two deeply characterized clinical V4 cohorts (`n = 65` and `n = 86`) as **mechanistic boundary cases** contrasting uniform read geometry against compound sequence-and-year archival confounding. Although our 100.0% extremal significance-flip rate reflects realistic statistical power in moderate clinical cohorts (*n* < 100; mean per-specification disagreement 0.064–0.269), larger cohorts (*n* > 500) will exhibit lower flip rates for strong biomarkers even though substantial analytical sensitivity persists in multi-thousand-sample studies [5]. In `PRJEB34168`, BMI missingness was confined exclusively to healthy controls (`13/39` versus `0/26` MS; Fisher’s exact *p* = 0.00087); single median imputation collapses control BMI variance across one-third of controls, which is why non-imputed complete-case models (`CC_adjusted`) were reported in parallel and confirmed closely concordant community attenuation (`2.53%` versus `2.48%` Bray-Curtis). In `PRJNA642975`, both the homogeneous `250 bp` restriction (`n = 49`; 8 full-length ASD cases [7 males, 1 female]) and the year-matched `ASD 2019 Only` read-length contrast (`n = 16`; 8 short versus 8 long) involve small group sizes that constrain asymptotic approximations and power for subtle effects; accordingly, year-adjusted full-ASD models (`n = 45`) were evaluated in parallel and reproduced the exact read-length direction on *Bacteroides* (`-3.13`, 99.2% significant) and *Acinetobacter* (`+4.17`, 84.2% significant). Notably, *Akkermansia* reached significance in 32.5% of `age + sex`-adjusted `250 bp` specifications versus 5.8% unadjusted, and *Acinetobacter* met 10% prevalence in only 40 of 120 `250 bp` specifications (8 `VSEARCH_97` pipelines *×* 5 DAA methods; significant only in `LinDA` [8/8] and `MaAsLin2` [8/8]). Similarly, the complete disappearance of PERMANOVA significance in full-cohort `M2` (`0.84%` Aitchison *R*^2^, `0.0%` significant) reflects both removal of compound batch artifacts and reduced power under moderate collinearity (`VIF = 3.23`), whereas the `4.40%` Aitchison difference (`100.0%` significant, median *p* = 0.003; homogeneous `betadisper` *p* = 0.824) inside `250 bp` restriction provides a dispersion-clean estimate of residual biological or unmeasured dietary differences, and *Acinetobacter*’s divergence between `250 bp` restriction (`+16/-0`) and collinear `M2` regression (`+12/-32`) illustrates persistent partial-coefficient sign instability under confounding. Because neither original clinical publication recorded per-sample DNA extraction batch or reagent-lot identifiers despite uniform single-kit protocols, residual wet-lab lot drift across multi-year waves (`2013–2017` in `PRJEB34168`; `2018–2019` in `PRJNA642975`) remains absorbed into categorical `collection_year`. Additionally, our standardized DAA configurations deliberately ran `ANCOM-BC2` with `pseudo_sens = FALSE` (where one-group-zero strata caused `41.99% DADA2` and `52.45% Deblur` taxon-row dropouts alongside `72.06%` in `VSEARCH_97`), `LinDA` without Winsorization, `MaAsLin2` with global rather than per-feature half-minimum zero replacement, `ALDEx2` with BH applied to expected *p*-values, and `DESeq2` with unshrunk MLE and default Cook’s distance censoring; enabling `pseudo_sens` `= TRUE` or LFC shrinkage would reduce method-specific false positives and extreme outliers (such as `Paraprevotella` in `PRJEB34168 M2`). Finally, counts were aggregated at the genus rank to align ASVs, sOTUs, 97% OTUs, and four taxonomies; strict complete-grid Block 1 filtering (`21` and `33` ubiquitous genera) excludes both database-reclassified taxa and `9/30` (`PRJEB34168`) or `29/62` (`PRJNA642975`) otherwise-ubiquitous genera dropped by `ANCOM-BC2` or `DESeq2` censoring, although within-database survivorship checks (`58–82` genera) verified identical dominance rankings. Species-level or strain-level profiling via full-length 16S or shotgun metagenomics warrants dedicated multiverse investigation [23, 24].

### Potential implications

This dual-tier audit and 1,440-specification multiverse benchmark establishes a quantitative end-to-end priority ranking for public 16S rRNA microbiome reuse and demonstrates context-dependent regime inversion across contrasting clinical archives. Across public repositories, canonical clinical MIxS tags remain nearly absent even in native BioSample XML (1.0% sample-level; 2.17% BioProject-weighted), while 72.0% omit clinical status completely. Even under 100.0% demographic completeness and uniform published wet-lab protocols, an undocumented FASTQ read-length and primer-trimming split compounded by a collection-year wave severely inflated apparent community-wide dysbiosis (*R*^2^ up to 19.50%), doubled multivariate dispersion, and inverted headline genus associations—distortions resolved independently by homogeneous-length, year-matched, and read-length-matched sub-cohort contrasts. Strictly balanced descriptive orthogonal sum-of-squares decompositions across all 24 pipelines (confirmed by nonparametric rank-η^2^, ω^2^, and within-database survivorship checks) establish that multivariable DAA estimator choice leads variance in sequencing-uniform cohorts (33.99%; categorical temporal curation 20.97%), whereas compound metadata and batch curation dominate sequence-compromised archives (43.72%; DAA method 19.51%). Two-way pipeline interactions account for an additional 21.2%–32.1% of variance, while QIIME 2 software versioning contributes 0.00% variance. Operationalizing these empirical thresholds through our four-stage curation, sequence-forensics, and 8–16-specification minimal multiverse protocol (Box 1), alongside automated FASTQ geometry indexing at repository ingestion, provides an immediately executable foundation for trustworthy clinical microbiome discovery.

Beyond 16S rRNA case-control reanalyses, our four-stage curation and 8–16-specification minimal multiverse protocol (Box 1) carries immediate implications for public nucleotide archive infrastructure, automated metadata curation, and clinical trial microbiome endpoints. Integrating automated FASTQ geometry profiling—recording empirical read-length quantiles, adapter/primer overhang rates, and Phred decay curves as immutable SRA and ENA RunInfo attributes at submission time— would expose hidden preprocessing splits before secondary investigators download terabytes of sequencing data [6]. Similarly, coupling large language model BioSample text harmonizers [7, 12, 13] with hard 72.0% true-omission stop gates, sequence-level batch detectors, and compact two-family multivariable multiverse checks can provide a standardized quality gate for shotgun metagenomic, mycobiome, and virome biomarker syntheses.

## Methods

### Study Architecture and Resource-Bounded Reproducibility

An integrated dual-tier design linked broad public-repository metadata characterization (Tier 1) with end-to-end multiverse modeling on clinical raw reads (Tier 2). All bioinformatic and statistical workflows were engineered to run reproducibly within a strict 14 GB effective memory ceiling on consumer-grade 10-core arm64 workstation hardware (16 GB unified memory). Version-locked, isolated conda environments separated `QIIME 2 2026.10`, `QIIME 2 2024.5`, and a native `R 4.4` / `Python 3.12` statistical stack. Every primary pipeline step was profiled via operating-system resident set size (RSS) telemetry to verify compliance with memory guardrails and confirm feasibility for decentralized laboratory reproduction.

### Tier 1 Public Repository Audit and Stratified Native BioSample XML Verification

Public 16S amplicon run records were retrieved programmatically from the ENA Portal API (`result=read_run`) across four ecological strata. These strata comprised `human_gut` (`tax_eq(408170)`), `human_non_gut` (oral, skin, and vaginal metagenomes), `soil` (`tax_eq(410658)`), and `aquatic` (marine and freshwater metagenomes). Queries were restricted to `library_strategy=`“`AMPLICON`” and `instrument_platform=`“`ILLUMINA`”. Multiple sequencing runs linked to the same BioSample accession were deduplicated deterministically prior to analysis so technical replicates could not distort compliance rates. Deduplication yielded 8,783 unique BioSamples spanning 407 BioProjects (`human_gut`: 4,500; `human_non_gut`: 1,486; `soil`: 1,484; `aquatic`: 1,313; median 10 samples per BioProject; maximum 645; top 10 BioProjects representing 28.85% of samples).

Each BioSample record was evaluated along three quantitative audit axes. Along the structural compliance axis, 12 MIxS-MIMS proxy attributes were audited (`instrument_platform`, `library_strategy`, `collection_date`, `geo_loc_name`, `env_medium`, `host`, `lat_lon`, `env_local_scale`, `env_broad_scale`, `host_sex`, `host_body_site`, and `host_status_or_disease`). Every entry was classified as a valid substantive value, a pseudo-missing placeholder, or an absent field. Pseudo-missing placeholders were identified via case-insensitive matching against 33 null tokens and prefixes (such as `missing`, `not applicable`, `not collected`, `not provided`, `unknown`, `na`, `none`, and `missing: control sample`). Along the lexical fragmentation axis, unique string counts and Shannon entropy (*H* = − ∑ *p*_*i*_ log_2_ *p*_*i*_, in bits) were computed across populated concepts (`country`, `environment_biome`, `environment_material`, `host_body_site`, `collection_date_format`, and `host_sex`). Along the logical consistency axis, declared country prefixes in `geo_loc_name` were checked against geographic bounding boxes across all 4,949 coordinate-bearing BioSamples. Collection dates were also compared against ENA `first_public` release dates to detect post-publication inversions and measure archival submission lag. Because BioSamples cluster within studies, we also computed BioProject-weighted (equal weight per study) compliance rates across all 407 BioProjects to confirm robustness against large-study dominance. To test whether lower compliance in human versus environmental strata reflected archival era confounding around MIxS standard milestones, all 8,783 BioSamples were further stratified by both `collection_year` (pre-/at-MIxS 1.0 *≤*`2011`, MIxS 1–4 `2012–2017`, MIxS 5.0 `2018–2021`, MIxS 6.0 `2022–2026`, and undated records) and `first_public` release year (`2014–2017`, `2018–2021`, `2022–2026`). Across every era, we computed sample-level MIxS-12 compliance, BioProject-weighted MIxS-12 compliance, and symmetric compliance restricted to the eight shared universal non-host attributes (`instrument_platform`, `library_strategy`, `collection_date`, `geo_loc_name`, `env_medium`, `lat_lon`, `env_local_scale`, and `env_broad_scale`; archived in `tier1_temporal_stratification.json` and `tier1_temporal_stratification.csv`).

The ENA `read_run` endpoint indexes a fixed relational projection rather than arbitrary user-defined XML tags. We therefore conducted a direct native BioSample XML audit to test whether low clinical completeness reflected API projection limits or submitter omission. Using a fixed random seed (`42`), 400 unique BioSamples (100 per ecological cohort, including 200 human samples spanning 92 unique human BioProjects) were sampled randomly, and full native XML documents were retrieved from the EBI/ENA Browser XML API. Every <`SAMPLE_ATTRIBUTE`> tag-value pair, <`TITLE`>, and <`DESCRIPTION`> node was parsed to classify host disease or health status into four mutually exclusive categories. Categories comprised (1) indexed directly in ENA `read_run`, (2) present in native XML under a canonical MIxS tag (`host_disease`, `host_status`, `health_state`, or `disease`), (3) buried in non-standard XML keys (`host_disease_stat`, `Group`, `host_genotype`, `phenotype`) or sample titles, and (4) genuinely absent or placeholder-only in native XML. Both sample-level and BioProject-weighted human XML rates were quantified alongside `host_sex` and anthropometric covariates (`host_age`, `age`, `body_mass_index`, `bmi`).

### Tier 2 Clinical Cohorts, Sequence Forensics, Harmonized Metadata, and Compound-Batch Sensitivity Designs

Candidate public human gut case-control BioProjects were screened against four inclusion criteria. Eligible studies required Illumina paired-end 16S rRNA V4 (`515F–806R`) reads, 60 to 100 participants backed by a peer-reviewed clinical publication, sequencing depth compatible with 48-pipeline processing under 14 GB RAM, and verifiable metadata omissions or confounders in BioSample records. Two contrasting cohorts were selected for mechanistic and multiverse analysis. Cohort 1 (`PRJEB34168` / `ERP117035`) examined gut microbiota profiles in relapsing-remitting multiple sclerosis (26 RRMS patients versus 39 healthy controls; n = 65; 1.212 GB compressed FASTQ; median 68,756 reads per sample) [35]. According to the original publication [35], stool specimens were preserved in RNAlater and uniformly extracted with the MoBio PowerSoil DNA Isolation Kit, followed by V4 PCR amplification (`F515`/`R806` primers, AccuPrime *Pfx* DNA Polymerase, 30 cycles) and 2 *×* 250 bp Illumina MiSeq sequencing; multi-year (`2013–2017`) extraction-batch or reagent-lot identifiers were not reported. Native BioSample records omitted `host_disease` and embedded group labels inside `Submitter Id` strings (`MS01`–`MS26` versus `Healthy01`–`Healthy39`). Records also used non-MIxS keys (`age`, `sex`, `body_mass_index`), spanned five discrete collection years (2013–2017) strongly and non-linearly associated with disease status (χ^2^ *p* = 0.0018; 8/9 MS in 2013 versus 24/29 healthy in 2014), and lacked BMI values in 13 of 65 participants (20.0%). Critically, all 13 missing BMI records occurred in healthy controls (13/39 healthy versus 0/26 MS; Fisher’s exact *p* = 0.00087), rejecting missing completely at random (MCAR). Cohort 2 (`PRJNA642975` / `SRP269299`) examined pediatric autism spectrum disorder (45 ASD cases versus 41 neurotypical [NT] controls; n = 86; 0.153 GB compressed FASTQ; median 20,341 reads per sample) [36]. According to the original publication [36], all stool specimens were uniformly extracted with the QIAGEN DNeasy PowerSoil Kit, amplified across V4 (`515F 5`’-GTGYCAGCMGCCGCGGTAA-3’ with 12-nt barcodes and `806R 5`’-GGACTACHVGGGTWTCTAAT-3’, KOD-Plus-Neo polymerase [TOYOBO], 30 cycles: 94 ^*°*^C for 20 s, 54 ^*°*^C for 30 s, 72 ^*°*^C for 30 s), prepared with the TruSeq DNA PCR-Free Sample Prep Kit, and sequenced via 2 *×* 250 bp Illumina HiSeq (Rhonin Biosciences Co., Ltd.); neither the published methods nor BioSample XML disclosed any extraction-kit change, primer-trimming divergence, or 2018-versus-2019 preprocessing split. Native BioSample records left `host_disease` empty in 100.0% of samples, placed `ASD` versus `NT` labels inside `host_genotype`, entered `Asia` under `env_broad_scale`, and displayed strong sex imbalance (70 males, 16 females) across 2018 and 2019 collection waves. All 302 FASTQ files were verified against ENA MD5 checksums. Per-sample read lengths, Phred quality trajectories, and 5’ primer occurrences (`515F`: GTGYCAGCMGCCGCGGTAA; `806R`: GGACTACNVGGGTWTCTAAT) were profiled prior to denoising.

#### Box 1. Actionable Four-Stage Curation, Sequence Forensics, and Minimal Multiverse Protocol for Reusing Public 16S rRNA Clinical Cohorts.

**Stage 1: Pre-Download Repository & Native XML Curation**

**Target Data & Attributes:** Deduplicate ENA `read_run` by BioSample (56.77% sample / 57.91% study MIxS-12 valid); parse native BioSample XML <`SAMPLE_ATTRIBUTE`>, <`TITLE`>, and <`DESCRIPTION`> for canonical `host_disease` (1.0% / 2.17%), custom keys (`host_disease_stat`, `Group`, `ref_biomaterial`, `host_genotype`, `Submitter Id`), and unindexed `sex`, `age`, and `body_mass_index`.

**Quantitative Red-Flag Triggers:** Match against 33 pseudo-missing placeholder tokens/prefixes (`missing`, `not applicable`, `not collected`, `unknown`, `na`, `missing:*`; 10.93% of `geo_loc_name`); verify `lat_lon` against country bounding boxes (1.21% mismatch); audit 2014–2026 release and collection eras (4.0-yr median lag; persistent 68.69% vs. 90.65% Shared-8 gap).

**Concrete Remediation & Execution Rule:** Recover the 27.0% (26.09% study-weighted) buried labels via rule/LLM parsing cross-checked against primary publications; enforce a hard stop at the 72.0% (71.74% study-weighted) true-omission ceiling and retrieve clinical supplementary tables rather than guessing phenotypes.

**Stage 2: Pre-Denoising FASTQ Sequence Forensics**

**Target Data & Attributes:** Profile MD5-verified raw FASTQ files per sample prior to denoising: R1/R2 read-length quantiles (251 bp uniform vs. 184/190 vs. 250 bp split), `515F`/`806R` 5^*′*^ primer overhang rates, Phred decay curves, and `collection_year` *×* `diagnosis` plus covariate-missingness cross-tabulations (even when published wet-lab protocols appear uniform).

**Quantitative Red-Flag Triggers:** Group-imbalanced read length or primer trimming (χ^2^ / Fisher’s *p* < 0.05; e.g., 82.2% short ASD vs. 0.0% NT); non-MCAR covariate missingness (13/39 controls vs. 0/26 MS missing BMI, *p* = 0.00087); heterogeneous multivariate dispersion via `betadisper` (*p* < 0.05; Aitchison *F* = 384.17).

**Concrete Remediation & Execution Rule:** Run `cutadapt` (`--p-no-discard-untrimmed`, `--p-minimum-length 150`) and calibrate truncation to post-trim 5th-percentile lengths (180/160 bp); model temporal waves strictly as `factor(collection_year)` (verify QR full rank and VIF *≤* 5.32); validate full-cohort `M2` against homogeneous-length (250 bp, *n* = 49) and year-matched sub-cohorts.

**Stage 3: Upstream Processing & Taxonomy Hygiene**

**Target Data & Attributes:** Configure ASV/sOTU denoising (`DADA2` or `Deblur`) and V4 classification (`SILVA 138.2` or `Greengenes2 2024.09`; avoid legacy `Greengenes 13_8` [14.78%–21.77% unclassified genera]) in version-locked environments (*≤* 14 GB RAM ceiling; observed peak RSS 5.98 GiB).

**Quantitative Red-Flag Triggers:** Aggressive `DADA2 truncQ = 20` cleavage on early-decaying R2 reads (96.1% merged-read loss [2.66M to 103.7k] in `PRJEB34168`); de-novo 97% `VSEARCH` OTU clustering on bimodal read lengths (12–18*×* inflation [27,345–31,133 OTUs] in `PRJNA642975`); unstripped `Greengenes2` clade suffixes depressing cross-DB Jaccard to 0.174–0.194.

**Concrete Remediation & Execution Rule:** Prefer `DADA2 truncQ = 2` with Phred-calibrated `truncLen` (or `Deblur`); strip rank prefixes, legacy brackets, and polyphyletic suffixes (`Bacteroides_H_857956` → `Bacteroides`) for +0.145 to +0.149 Jaccard gain. Safe to upgrade `QIIME 2` (`dada2` 1.30.0→1.38.0, `vsearch` 2.22.1→2.30.4, `cutadapt` 4.9→5.2, `scikit-learn` 1.4.2→1.7.1, `deblur` 1.1.1 fixed; 0.00% variance) when CLI flags and retrained classifiers match.

**Stage 4: Practical Minimal Multiverse (8–16 Specs)**

**Target Data & Attributes:** Execute a compact 8–16-specification factorial grid instead of 1,440 runs: 1–2 clean primary tables (`DADA2 truncQ` `= 2` + `SILVA 138.2` [*±* `Deblur` or suffix-stripped `GG2 2024.09`]) *×* 2 adjusted covariate models (`M1` vs. categorical-batch/year `M2` [plus `CC_adjusted`]) *×* 2 prevalence thresholds (5%, 10%) *×* 2 distinct DAA families.

**Quantitative Red-Flag Triggers:** Complete-case deletion on non-MCAR covariates (+24.5% Bray–Curtis *R*^2^ inflation to 5.19%); FWL-violating two-stage covariate residualization; unlogged `ANCOM-BC2` sparse-stratum `NA` values (2.72%–66.01%) or `DESeq2` Cook’s censoring (1.83%–11.80%); directional sign flips (13.05%–17.07% of ever-significant genera).

**Concrete Remediation & Execution Rule:** Estimate exposure and confounders jointly in full-rank models pairing *≥* 1 triad estimator (`ALDEx2`, `LinDA`, or `MaAsLin2`; ρ = 0.93–0.99) with `ANCOM-BC2` or `DESeq2`; mask `ANCOM-BC2 NA`-LFC rows before BH-FDR and report censoring rates; claim biomarkers only when log_2_ FC sign and *q* < 0.05 agree across families, 5%/10% prevalence, and dispersion-clean sub-cohorts.

Three harmonized metadata states (`M0`, `M1`, and `M2`) were defined on the complete sample sets (`n = 65` in `PRJEB34168`; `n = 86` in `PRJNA642975`) to maintain strict conceptual symmetry across both cohorts:

- `M0` (`M0_unadjusted`): Naive unadjusted case-control modeling (`∼ case_binary`) after minimal group-label recovery.
- `M1` (`M1_normalized`, **Core Demographics)**: Adjustment for standardized core host demographics that were 100.0% complete in both cohorts (`∼ case_binary + host_age + host_sex`).
- `M2` (`M2_adjusted`, **Full Confounder and Batch Control)**: Adjustment for all documented clinical, categorical temporal, and sequence-level confounders. Discrete temporal identifiers (`collection_year`) and batch variables were strictly modeled as categorical factors (`factor()`) rather than continuous linear slopes. In `PRJEB34168`, `M2` modeled `∼ case_binary + host_age + host_sex + host_bmi_imputed + factor(collection_year)` using median BMI imputation (27.3 kg/m^2^, matching the observed healthy median) to retain all 65 samples alongside non-imputed complete-case validation. In `PRJNA642975`, cross-tabulating collection year against read-length batch revealed four occupied strata (`2018` short ASD: 29; `2019` short ASD: 8; `2019` long ASD: 8; `2019` long NT: 41), making the joint model `∼ case_binary + host_age + host_sex + fastq_read_len_batch + factor(collection_year)` strictly full rank (6/6 columns; variance inflation factors: `case_binary` 3.23, `fastq_read_len_batch` 5.32, `collection_year` 3.11, `host_age` 1.05, `host_sex` 1.02).

Dedicated sensitivity series were executed across all 24 primary pipelines per cohort (10% prevalence threshold; five multivariable DAA estimators plus marginal PERMANOVA and `betadisper`) to disentangle non-random missing BMI, batch-disease collinearity, and collection-year confounding:

- **Missing-BMI Complete-Case Sensitivity in** `PRJEB34168` (`n = 52`): Excluding the 13 healthy participants missing BMI values, both complete-case unadjusted (`CC_unadjusted`: `∼ case_binary`) and complete-case adjusted (`CC_adjusted`: `∼ case_binary + host_age + host_sex + host_bmi + factor(collection_year)`) models were fitted to separate non-random sample-dropout inflation from covariate control and cross-check single-value BMI imputation.
- **Compound-Batch Disentanglement Sub-Cohorts in** `PRJNA642975`: Because shortened 184–190 bp reads (37/45 ASD versus 0/41 NT) and the 2018 collection wave (29/37 short ASD) overlapped with diagnosis, four targeted sub-cohort experiments isolated each effect cleanly without regression collinearity: (a) the **Homogeneous 250 bp Sub-Cohort** (`n = 49`: 8 full-length 250 bp ASD cases [7 males, 1 female] versus all 41 full-length 250 bp NT controls, all collected in 2019, evaluated both unadjusted and adjusted for `host_age + host_sex`); (b) the **Year-Matched 2019-Only Within-ASD Read-Length Contrast** (`n = 16`: 8 shortened 190 bp ASD versus 8 full-length 250 bp ASD collected exclusively in 2019, isolating pure read-length truncation with diagnosis and year fixed); (c) the **Read-Length-Matched Short-Only Within-ASD Collection-Year Contrast** (`n = 37`: 29 shortened 2018 ASD versus 8 shortened 2019 ASD, isolating pure temporal wave effects with diagnosis and read length fixed); and (d) the **Full Within-ASD Batch Contrast** (`n = 45`: 37 shortened versus 8 full-length ASD, evaluated unadjusted, age-and-sex-adjusted, and fully adjusted for `host_age + host_sex + factor(collection_year)`).

### Structured 24-Condition Primary Bioinformatic Multiverse and Nomenclature Harmonization

Each cohort was processed through 24 structured primary pipeline configurations (48 genus matrices total) spanning four upstream axes (Table 5). Stage A (import, primer removal where required, and denoising or OTU clustering) was cached once per unique environment-and-parameter setting. Stage B applied V4-specific Naive Bayes classifiers matched to the exact `scikit-learn` release of each QIIME 2 environment (`1.7.1` in `QIIME 2 2026.10`; `1.4.2` in `QIIME 2 2024.5`). In Block 3 (`C22–C24` versus `C12/C15/C18`), both Stage A denoising/clustering and Stage B taxonomic classification were executed independently inside each version-locked conda environment (`QIIME 2 2024.5.1` [Python `3.9.19`, R `4.3.3`] versus `QIIME 2 / rachis 2026.10.1` [Python `3.12.16`, R `4.5.2`]) under strictly matched CLI parameters. Beyond `q2-feature-classifier` (`2024.5.0` to `2026.10.0`; `scikit-learn 1.4.2` to `1.7.1` with retrained V4 classifiers), this release jump encompassed major plugin and underlying algorithm upgrades in `q2-dada2` (`2024.5.0` to `2026.10.1`; Bioconductor `dada2 1.30.0` to `1.38.0`), `q2-vsearch` (`2024.5.0` to `2026.10.0`; `vsearch 2.22.1` to `2.30.4`), and `q2-cutadapt` (`2024.5.0` to `2026.10.0`; `cutadapt 4.9` to `5.2`). By contrast, although the `q2-deblur` plugin wrapper incremented (`2024.5.0` to `2026.10.0`), its underlying `deblur` core binary remained unchanged at version `1.1.1` (while upstream `vsearch merge-pairs` and `cutadapt` preprocessing steps updated). In `PRJEB34168` (uniform 251 bp primer-free reads), `DADA2` truncation lengths were set to `240/220` bp (`QC_lenient`, `truncQ = 2`) and `220/200` bp (`QC_strict`, `truncQ = 20`). In `PRJNA642975`, paired-end `cutadapt` primer trimming (`--p-no-discard-untrimmed`, `--p-minimum-length 150`) preceded denoising. Empirically calibrated truncation lengths (`180/160` bp lenient; `170/155` bp strict) retained all 86 samples with balanced 51–57% non-chimeric read recovery across both read-length batches. `Deblur` (`denoise-16S` after read joining and `q-score` filtering at `minQ = 4` versus `20`) and `VSEARCH` 97% de-novo OTU clustering (`cluster-features-de-novo` after `uchime-denovo` chimera removal) were executed in parallel.

**Table 5.** Seven-axis analytical multiverse design encompassing 48 primary genus matrices (24 per cohort), three strictly balanced orthogonal factorial blocks (Block 1: 1,080 core specs; Block 2: 720 4-DB specs; Block 3: 360 version-isolation specs), and 1,440 total multivariable DAA specifications.

| Analytical Axis | Levels | Evaluated Settings | Design Role and Execution Parameters |
|---|---|---|---|
| **1. Quality Trimming** | 2 | QC_lenient, QC_strict | truncQ = 2 vs. 20 (DADA2); minQ = 4 vs. 20 (Deblur/VSEARCH); cohort-calibrated truncation |
| **2. Denoiser / OTU** | 3 | DADA2, Deblur, VSEARCH_97 | ASV error model (4 threads), sOTU (2 jobs), 97% de-novo OTU + uchime-denovo (4 threads) |
| **3. Reference Database** | 4 | SILVA 138.2, SILVA 138, GG2 2024.09, GG 13_8 | V4 (515F-806R) Naive Bayes classifiers (classify-sklearn, batch size 2,000, 1 worker) |
| **4. QIIME 2 Release** | 2 | 2026.10, 2024.5 | Block 1 Core (18 tables: 2 QC × 3 Denoiser × 3 Modern DBs) + GG 13_8 (3) + 2024.5 (3) |
| **5. Metadata State** | 3 | M0, M1, M2 | Harmonized: unadjusted (M0), age + sex (M1), full clinical/categorical-year/batch (M2) |
| **6. Multivariable DAA** | 5 | ALDEx2, ANCOM-BC2, DESeq2, LinDA, MaAsLin2 | Joint covariate estimation on native log<sub>2</sub> FC scale; BH-FDR (*q* < 0.05); fixed seed 42 |
| **7. Prevalence Filter** | 2 | 5%, 10% | Minimum non-zero sample fraction per genus; Unassigned reads excluded prior to DAA testing |

Every primary feature table was exported as both database-native genus strings (`raw_genus`) and harmonized canonical genus identifiers (`canonical_genus`) to separate nomenclature formatting from sequence reclassification. Canonical harmonization stripped rank prefixes (`d__`, `k__`, `g__`) and removed legacy Greengenes square brackets (`[Ruminococcus]` to `Ruminococcus`). It also stripped `Greengenes2` and `GTDB` polyphyletic alphanumeric suffixes (`Bacteroides_H_857956` to `Bacteroides`; `Phocaeicola_A` to `Phocaeicola`) and labeled unresolved lineages by their lowest named parent taxon (`Unclassified_<rank>__<taxon>`). Cross-database Jaccard overlap between `SILVA 138.2` and `Greengenes2 2024.09` was evaluated on identical `DADA2 QC_lenient` ASVs before and after harmonization.

### Multivariable Differential Abundance, PERMANOVA with PERMDISP, and Three-Block Descriptive Orthogonal Variance Decomposition

Community beta-diversity associations were tested across all 48 primary tables and three harmonized metadata states (`288` main PERMANOVA models plus `432` sensitivity PERMANOVA models). Marginal permutational multivariate analysis of variance (`vegan v2.7-5`, `adonis2`, 999 permutations, `by =` “`margin`”, seed `42`) was applied to Bray-Curtis relative-abundance dissimilarities and Aitchison centered log-ratio (CLR, pseudocount `0.5`) Euclidean distances. Because PERMANOVA can confound centroid shifts with heterogeneous multivariate dispersion under unbalanced group sizes, homogeneity of multivariate dispersions (PERMDISP) was evaluated systematically across all 48 primary tables and all sensitivity regimes via `vegan::betadisper` and `permutest` (999 permutations, seed `42`; 336 total PERMDISP evaluations). Standard deviations reported across the 24 primary pipelines quantify analytical dispersion across non-independent workflows rather than independent sampling error.

Genus-level differential abundance was evaluated in `R v4.4` across five multivariable statistical frameworks estimating disease and confounder parameters jointly on the common log_2_ FC scale within a full-rank design matrix:

i. `ALDEx2` (`ALDEx2 v1.38.0` Bioconductor package): Dirichlet Monte Carlo sampling (`128` instances, `denom =` “`all`”) paired with generalized linear modeling (`aldex.glm`), with BH-FDR applied across expected genus *p*-values for uniform cross-method thresholding.
ii. `ANCOM-BC2` (`ANCOMBC v2.8.0` Bioconductor package with `CVXR v1.0-15`): Multigroup log-linear modeling with sample-specific bias correction (`ancombc2`, `s0_perc = 0.05`, `struc_zero = FALSE`, `pseudo_sens = FALSE`, natural-log estimates divided by ln 2) [30]. Setting `pseudo_sens = FALSE` disabled ANCOM-BC2’s optional pseudo-count sensitivity filter to retain raw log-linear test statistics across all specifications; whenever `ancombc2` returned `NA` effect sizes for sparse strata, its default `p = 1.0` sentinel was masked to `NA` prior to BH-FDR adjustment so unestimated taxa did not artificially inflate the multiple-testing denominator.
iii. `DESeq2` (`DESeq2 v1.46.0` Bioconductor package): Negative-binomial generalized linear modeling with zero-tolerant geometric-mean scaling (`sfType =` “`poscounts`”), unshrunk maximum-likelihood log_2_ FC Wald testing, and default Cook’s distance outlier censoring (explicitly tracked in our taxon dropout audit).
iv. `LinDA` (closed-form `R v4.4` implementation following Zhou et al. [28]): Ordinary least squares (`lm.fit`) on log_2_-CLR transformed counts (`pseudocount = 0.5`) with Sheather–Jones kernel-mode compositional bias correction (`stats::density`, `bw =` “`SJ`”), omitting optional 97% Winsorization and adaptive zero imputation to isolate pure mode-corrected CLR linear regression deterministically across every specification.
v. `MaAsLin2` (closed-form `R v4.4` implementation following Mallick et al. [25]): Total-sum scaling (`TSS`) computed on full sample library sizes prior to prevalence filtering, global half-minimum zero replacement (pseudo = 0.5 *×* min_>0_ TSS, rather than the official package’s per-feature half-minimum), log_2_ transformation, and multivariable ordinary least squares (`lm.fit`).

Two-stage rank residualization (regressing abundance on covariates alone before two-sample Wilcoxon testing) was excluded from multivariable specifications because projecting covariates without simultaneously projecting the exposure violates the Frisch–Waugh–Lovell theorem and biases disease estimates under correlated batch designs; unadjusted `Wilcoxon_CLR` was archived solely for covariate-free `M0` reference checks. Continuous covariates (`host_age`, `host_bmi`, `host_bmi_imputed`) were z-standardized before modeling, categorical temporal and batch covariates (`collection_year`, `host_sex`, `fastq_read_len_batch`) were enforced as discrete factors, design matrices were checked for full column rank via QR decomposition, and Benjamini-Hochberg false discovery rate (BH-FDR, *q* < 0.05) adjustment was applied across finite *p*-values within every specification.

Across all genera tested in at least 10 specifications, three stability indices were computed. **Significance-Flip Rate** measured the fraction of ever-significant genera (*q* < 0.05) becoming non-significant in at least one specification (accompanied by mean per-specification disagreement rate to contextualize this extremal indicator). **Significant Sign-Flip Rate** measured the fraction of ever-significant genera reaching *q* < 0.05 in both positive (log_2_ FC > 0) and negative (log_2_ FC < 0) directions. **Single-Axis Perturbation Concordance** evaluated mean pairwise Spearman ρ of log_2_ FC vectors and non-empty Jaccard overlap of *q* < 0.05 sets across specification pairs differing on exactly one axis.

Because multiverse specifications are deterministic transformations of identical cohorts rather than independent Gaussian draws, and because diagnostic auditing of seven-axis random-intercept REML mixed models (`lme4 v2.0-6`) revealed **96.2% (**`154/160`**) singular boundary fits (**`isSingular == TRUE`) and **99.4% (**`159/160`**) Shapiro–Wilk residual non-normality** on native log_2_ FC and `-log10(p)` (96.9% [`155/160`] singular on within-specification z-standardized log_2_ FC; logged in `reml_singularity_diagnostic.json`) when forcing two-level fixed factors (`QIIME 2 Version`, `QC`, `Prevalence`) and ordered nested `Metadata` states into Gaussian random effects, we rejected singular REML as a primary estimator. Instead, we quantified analytical variance across **all 24 primary pipelines** using **non-inferential, descriptive orthogonal sum-of-squares decomposition (**η^2^ = **SS**_**term**_/**SS**_**Total**_) on **native** log_2_ **FC** (shared identically across all five DAA estimators, avoiding cross-specification standardization denominator artifacts) and capped `-log10(p)` (floored at *p* = 10^−16^). Because no *F*-tests or *p*-values are computed, the orthogonal Pythagorean identity (∑ η^2^ *≡* 100.0%) holds algebraically without requiring normality, homoscedasticity, or observation independence. To verify invariance against heavy tails, extreme unshrunk `DESeq2` outliers, and unequal factor degrees of freedom across two-to-five-level axes, every block simultaneously computed **nonparametric rank-transformed** η^2^ (exact orthogonal SS on within-genus average ranks), **degrees-of-freedom-adjusted** ω^2^, and **both mean and median (IQR)** across ubiquitous core genera:

i. **Block 1 — Balanced 6-Axis Core (****1**,**080** **specifications;** `540` **per cohort)**: Restricted to `C01–C18` (`2 QC` *×* `3 Denoiser` *×* `3 Modern DBs [SILVA 138.2, SILVA 138, GG2 2024.09]` *×* `3` `Metadata` *×* `5 DAA` *×* `2 Prevalence` in `QIIME 2 2026.10`) across ubiquitous core genera (`21` in `PRJEB34168` and `33` in `PRJNA642975`, after excluding `9/30` and `29/62` otherwise-ubiquitous genera carrying `ANCOM-BC2` sparse-stratum `NA`s or `DESeq2` Cook’s censoring), extracting all 6 main effects, **all** 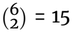 **two-way interactions**, and genuine *≥* 3-way higher-order interactions.
ii. **Block 2 — Balanced 4-Database Legacy Extension (**`720` **specifications;** `360` **per cohort)**: Restricted to `C10–C21` (`QIIME` `2 2026.10`, `QC_strict`: `4 DBs [SILVA 138.2, SILVA 138, GG2` `2024.09, GG 13_8]` *×* `3 Denoiser` *×* `3 Metadata` *×* `5 DAA` *×* `2 Prevalence`; `16` MS and `28` ASD ubiquitous genera), measuring legacy database impact with zero design imbalance.
iii. **Block 3 — Balanced QIIME 2 Version Isolation (**`360` **specifications;** `180` **per cohort)**: Restricted to matched `QC_strict` + `GG2 2024.09` pairs (`C12/C15/C18` [`2026.10`] versus `C22/C23/C24` [`2024.5`]: `2 Versions` *×* `3 Denoiser` *×* `3 Metadata` *×* `5 DAA` *×* `2 Prevalence`; `61` MS and `85` ASD ubiquitous genera), quantifying exact unconfounded software version variance with zero boundary singularity.
iv. **Within-Database Survivorship Sensitivity Check**: To verify that requiring identical canonical genus names across all three modern databases did not distort factor rankings, Block 1 was repeated independently within each database (`SILVA 138.2`, `SILVA 138`, `GG2 2024.09`; `58–60` ubiquitous genera in `PRJEB34168` and `70–82` in `PRJNA642975`).

## Availability of source code and requirements

- Project name: Microbiome Metadata Audit and 1,440-Specification Multiverse Benchmark
- Project home page: https://github.com/hakubishin014/microbiome-multiverse-audit
- Archived version (DOI): https://doi.org/10.5281/zenodo. 25087010
- Operating system(s): macOS (`arm64` and `x86_64` via Rosetta 2) and Linux (including Google Colaboratory)
- Programming language: Python (`v3.9`–`v3.12`), R (`v4.4`), and POSIX Bash
- Other requirements: `micromamba` or `conda` with locked environment manifests (`QIIME 2 2026.10`, `QIIME 2 2024.5`, `ALDEx2 v1.38.0`, `ANCOMBC v2.8.0`, `DESeq2 v1.46.0`, `vegan v2.7-5`, `lme4 v2.0-6`)
- License: MIT License
- Any restrictions to use by non-academics: None

## Data availability

The data sets supporting the results of this article—including the 8,783-BioSample Tier 1 metadata audit tables, BioProject cluster-sensitivity ledger (`tier1_cluster_sensitivity.json`), temporal stratification ledger (`tier1_temporal_stratification.json`, `tier1_temporal_stratification.csv`), 400-sample native BioSample XML audit ledger, curated Tier 2 `M0`/`M1`/`M2` metadata files, 48 exported primary genus and ASV matrices, 1,440 multivariable differential abundance outputs, 720 PERMANOVA models, 336 PERMDISP (`betadisper`) evaluations, taxon-dropout and REML singularity diagnostics (`taxon_dropout_audit.csv`, `reml_singularity_diagnostic.json`), compound-batch and complete-case sensitivity outputs, Google Colab notebooks, and cryptographic SHA256 checksums (`REPRODUCIBILITY.md` and `CHECKSUMS.sha256`)—are available in the Zenodo repository (https://doi.org/10.5281/zenodo.25087010) for open community reuse and permanent archival cross-linking. Raw 16S rRNA amplicon sequencing reads reanalyzed in Tier 2 are publicly available in the European Nucleotide Archive and NCBI Sequence Read Archive under BioProject accessions `PRJEB34168` (`ERP117035`) and `PRJNA642975` (`SRP269299`).

## Declarations

## List of abbreviations

ALDEx2: ANOVA-Like Differential Expression tool version 2
ANCOM-BC2: Analysis of Compositions of Microbiomes with Bias Correction 2
ASD: autism spectrum disorder
ASV: amplicon sequence variant
BH-FDR: Benjamini–Hochberg false discovery rate
BMI: body mass index
CLR: centered log-ratio
DAA: differential abundance analysis
ENA: European Nucleotide Archive
FAIR: Findable, Accessible, Interoperable, and Reusable
FWL: Frisch–Waugh–Lovell
GTDB: Genome Taxonomy Database
LFC: log2 fold change
LLM: large language model
MIxS: Minimum Information about any (x) Sequence
NT: neurotypical
OTU: operational taxonomic unit
PERMANOVA: permutational multivariate analysis of variance
PERMDISP: permutational analysis of multivariate dispersions
QC: quality control
REML: restricted maximum likelihood
RRMS: relapsing-remitting multiple sclerosis
RSS: resident set size
sOTU: sub-operational taxonomic unit
SRA: Sequence Read Archive
TSS: total-sum scaling
VIF: variance inflation factor

## Ethical Approval

Not applicable. This study reanalyzed publicly archived, de-identified sequencing reads and sample metadata from ENA and NCBI BioSample.

## Consent for publication

Not applicable.

## Competing Interests

The authors declare that they have no competing interests.

## Funding

This research received no specific grant from any funding agency in the public, commercial, or not-for-profit sectors.

## Author’s Contributions

Following the CRediT (Contributor Roles Taxonomy) standard: **S.K**. (Sora Kato): Conceptualization, Methodology, Software, Validation, Formal analysis, Investigation, Data curation, Writing – original draft, Writing – review & editing, Visualization, Project administration. **S.N**. (Shoji Nishimura): Conceptualization, Supervision, Project administration, Writing – review & editing. All authors read and approved the final manuscript.

## Declaration of Generative AI and AI-Assisted Technologies

In compliance with ICMJE and open preprint transparency guidelines on Generative AI and AI-Assisted Technologies, the authors provide the following three-point disclosure: (1) **Model and Tool Identification:** The authors utilized the Google Antigravity agentic integrated development environment powered by Google Gemini large language models during November–December 2026. (2) **Scope and Sections of Use:** Assistance was restricted to Python, R, and LATEX pipeline script implementation (`Methods` and supporting source code), automated unit-test suite generation, and English prose polishing and structural formatting across the `Abstract`, `Background`, `Data Description`, `Analyses`, `Discussion`, `Potential implications`, and `Methods` sections. No synthetic data, statistical outputs, or unverified bibliographic references were generated by AI. (3) **Human Verification and Accountability:** Every public dataset download, MD5/SHA256 checksum, bioinformatic and statistical execution, numerical value, figure, and Crossref/EuropePMC bibliographic DOI record was independently audited and verified by the human authors, who assume full responsibility for the integrity, accuracy, and originality of the manuscript.

## Acknowledgements

Not applicable.

## Notes

https://doi.org/10.5281/zenodo.25087010

### Competing Interest Statement

The authors have declared no competing interest.

